# Bobbing Display Structure in the Galápagos Lava Lizard Sister Species *Microlophus habelii* and *Microlophus bivitattus*: A Comparative Study

**DOI:** 10.64898/2026.12.04.771439

**Authors:** Joseph M. Macedonia, David L. Clark, John W. Rowe, Morgan R. Fonley, Carlos A. Valle

## Abstract

Behavioral biologists have long been captivated by the diversity of displays witnessed in the contexts of courtship and male contests. Of particular interest is variation in display structure among closely related species, especially sympatric congeners. In sympatry, selection should favor display distinctiveness that increases conspecific-heterospecific discrimination. Yet, many species that have evolved in isolation from congeners also exhibit unique display structure – an outcome usually attributed to genetic drift. The Galápagos Lava Lizards are an ideal group for studying the evolution of display structure in isolation. Lava Lizards comprise a small clade of island-dwelling iguanians in the genus *Microlophus* (Family: Tropiduridae). Two independent radiations of Lava Lizards arose in the Galápagos from separate founding events: a Western radiation, composed of seven to nine allopatric species, and an Eastern radiation, consisting of two allopatric species: *Microlophus habelii* and *M. bivitattus*. In the Eastern radiation, the little-studied *M. habelii* is endemic to Isla Marchena – a small (∼180 km^2^) uninhabited island in the northern region of the Galápagos archipelago. In contrast, *M. bivittatus,* which is endemic to the larger island of San Cristóbal (∼560 km^2^), has been the focus of extensive behavioral and ecological research. Like most iguanians, Lava Lizards exhibit species-specific “signature” bobbing displays in the presence of conspecifics, and males may produce these displays frequently to broadcast occupation of a territory. To our knowledge, *M. habelii* and *M. bivittatus* are the only Lava Lizards that also perform a context-specific “two-bob” display: a double-bob that is enacted immediately before each locomotor movement in a series of short-distance movements. In this study we compare signature displays and two-bob displays between *M. habelii* and *M. bivittatus* by using two complementary techniques: a conventional “unit-based” method and a Fourier transform-based method. After quantifying display structural features, we use Principal Components Analysis (PCA) to distill numerous descriptor variables down to a few normally distributed principal components (PCs). The PCs then are entered into a Discriminant Function Analysis (DFA) to determine how well the functions can assign a given display to the correct species. Results showed that assignments of signature displays to species were highly accurate, even in “cross-validation” sub-analyses where the display being classified was not used in deriving the discriminant functions that classified it. In contrast, assignments of two-bob displays to species were far less accurate than signature displays, indicating weaker species-specificity in two-bob display structure.

---

In the dynamic social contexts of courtship and male combat, ritualized display behavior can serve as a reliable indicator of species identity (Ryan and Rand 1993; Ord and Stamps 2009; Tinghitella et al. 2017). Conspecific display recognition (CDR) therefore should be particularly important for sympatric congeners that are similar in appearance (Carpenter and Ferguson 1977; Mann et al. 2017; Ledamoisei et al. 2025). Although sexual selection has been shown to drive differentiation of species-specific displays in sympatric congeners (Ptacek 2000; Ord et al. 2001; Losos 2009; Stanger-Hall and Lloyd 2015), diversification in display structure also has been documented in species that have evolved in isolation (Clark et al. 2015). In such cases, evolutionary change in stereotyped signals usually is attributed to genetic drift (Carpenter 1966; Kronforst and Gilbert 2008; Campbell et al. 2010), although selection may contribute to that change in response to local environmental factors (Endler 1992; Pröhl et al. 2006; Ng et al. 2012; Kemp et al. 2018; Fleishman et al. 2022; Sanderson et al. 2026).

The Galápagos Lava Lizards are an interesting and tractable group in which to explore the evolution of visual displays. Lava Lizards comprise a small clade of island-restricted iguanians in the genus *Microlophus* (Family: Tropiduridae). Two independent radiations of Lava Lizards arose from different founding events: a Western radiation, consisting of seven to nine allopatric species, and a small Eastern radiation, consisting of two allopatric species: *Microlophus habelii* and *M. bivitattus* (Kizirian et al. 2004; Benavides et al. 2009; Torres-Carvajal 2024). In the Eastern radiation, the relatively unstudied *Microlophus habelii* is endemic to Isla Marchena – a small (≈ 180 km^2^) uninhabited island in the northern region of the Galápagos archipelago (Clark et al. 2026). By comparison, *Microlophus bivitattus*, whose display behavior we have researched extensively (Clark et al. 2015, 2016, 2017, 2019, 2023; Macedonia et al. 2019, 2023), is endemic to the larger, inhabited island of San Cristóbal (∼560 km^2^) in the southeastern Galápagos. *Microlophus bivittatus* and *M. habelii* diverged about 0.4 MYA (Benavides et al. 2009) when a raft of vegetation carrying lizard adults and/or eggs is presumed to have drifted on the Humbolt Current from San Cristóbal 160 km northwest to Marchena (Kizirian et al. 2004). The *M. habelii-M. bivitattus* species pair is the sister group to *M. occipitalis* on the South American mainland, and it has been postulated that a progenitor of *M. bivitattus* rafted on the Humbolt Current rafted from coastal Ecuador to San Cristóbal about 2.3 MYA (Ali and Aitchison 2004; Benavides et al. 2009).

Like most iguanians, Lava Lizards perform bobbing displays (i.e., “headbobs” or “pushups”) in which the forequarters or entire body is vertically displaced in a stereotyped sequence of movements (Carpenter 1966; Clark et al. 2015). Termed “signature displays” due to their species specificity (Stamps and Barlow 1973), these motion signals are produced while patrolling territories or when engaged in contests over territory or mates. In the genus *Microlophus*, signature displays are almost always performed in a display series, or “volley” (Carpenter 1966; Jenssen 1977; Figs 1, 2; Supplemental Videos S1, S2). Previously we have detailed signature display structure in four Lava Lizard species: *Microlophus albemarlensis* on Isabella, *M. bivittatus* on San Cristóbal, *M. grayii* on Floreana, and *M. indefatigabilis* on Santa Cruz (Macedonia et al. 2019, 2023). *Microlophus bivittatus* and *M. habelii* also perform “two-bob” displays, in which a double-bob immediately precedes travel over a short-distance (less than one body length) in a series of such movements (Clark et al. 2019, 2023; Macedonia et al. 2019, 2023; Supplemental Videos S3, S4). (For a discussion of the structural and contextual relationships of the two-bob display with the “jiggling”, “nodding”, “shuddering”, and “shudderbob” displays of *Anolis* and *Sceloporous*, see Macedonia et al. 2019).

**Figure 1.**
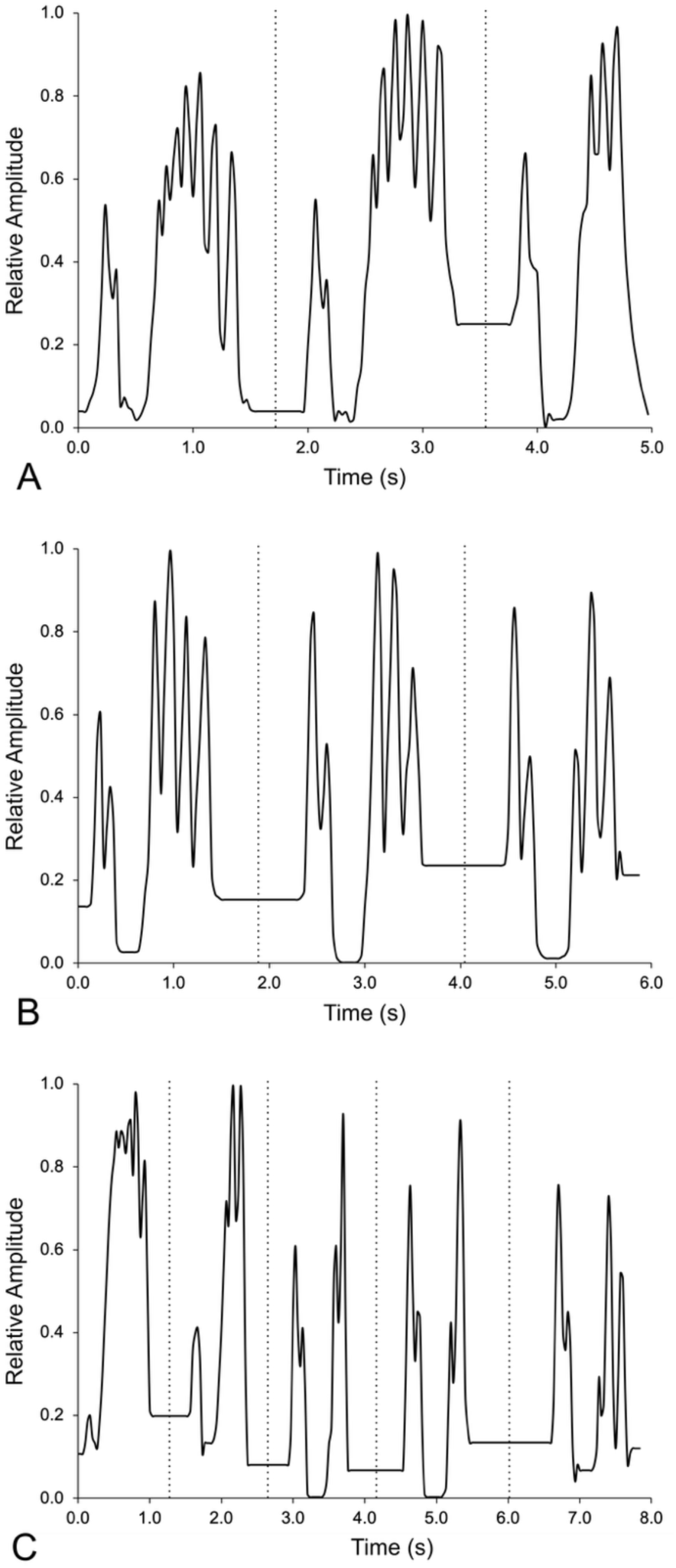
(A-C) Examples of *M. habelii* signature display volleys. The number of Unit 3 bobs tends to be largest in the first display of the volley.

**Figure 2.**
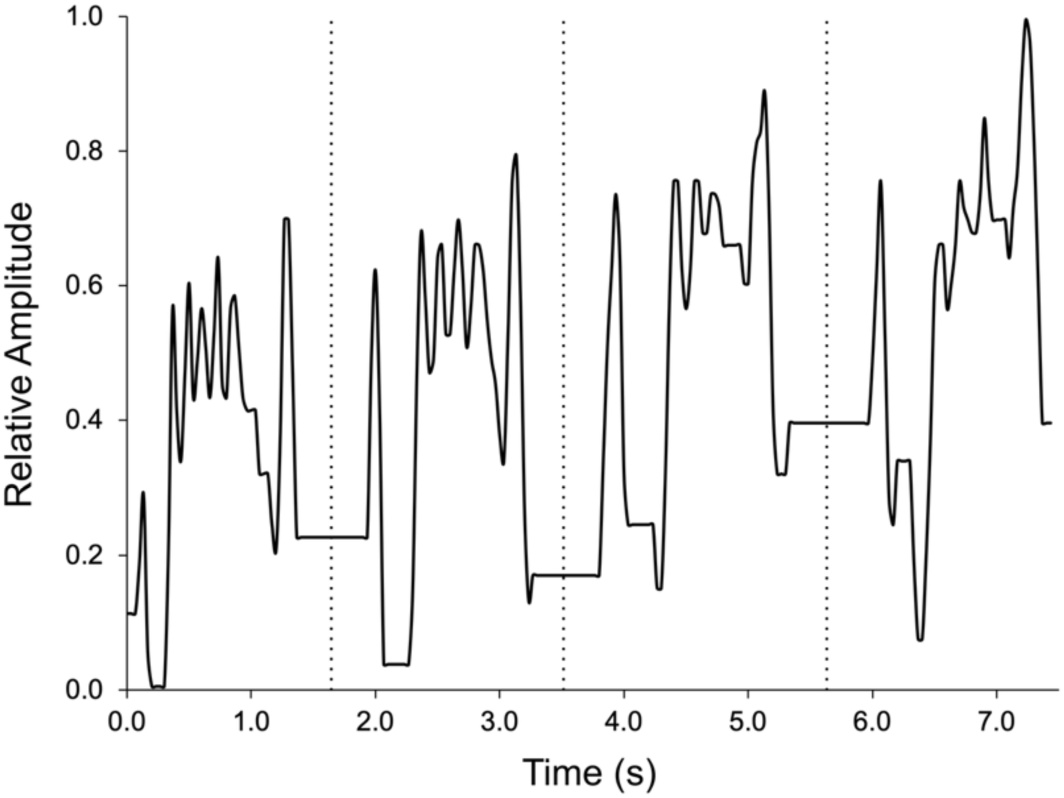
Examples of *M. bivitattus* signature display volleys. Legend as in Fig. 1.

In this study we compare signature displays and two-bob displays between *M. habelii* and *M. bivitattus*. Although Macedonia et al. (2019) included *M. bivittatus* in their study of displays from four Lava Lizard species, here we expand the number of measures we use to quantify the complex “Unit 3” in those displays to better characterize their structure. We utilized two complementary methodologies to describe displays. First, we partitioned displays into “units” (i.e., parcels) prior to measurement, which is the conventional technique for quantifying bobbing displays (e.g., Carpenter and Grubitz 1961; Jenssen 1977). Second, we used a Fourier transform-based approach that deconstructs a bobbing display into a series of sinusoidal waves (Fleishman 1988; Macedonia et al. 2019, 2021, 2023). Results from our earlier work indicate that neither analytical method is consistently superior for distinguishing displays of different taxa in Discriminant Function Analysis (DFA). Thus, we employ both methods to determine how well bobbing displays can be identified reliably to species in *M. habelii* and *M. bivitattus*.

## Materials and Methods

### Study Area

Our *M. habelii* study area on Marchena (longitude: –90.5105, latitude: 0.30222; datum WGS84) was located within a large coastal beach habitat (Playa Negra) in the southwest of the island. This area consisted primarily of black basaltic sand interspersed with thick tangles of beach vegetation. Lava rocks scattered throughout the beach habitat formed rocky outcrops at the ecotone between coastal and arid zones. Clark et al. (2026) provide detailed descriptions of the vegetation in our study area, as well as temperatures in various microhabitats where subjects were observed. High substrate temperatures on the black lava sands restricted subject observation periods to 0700 – 1000 h in the morning and 1600 – 1800 h in the late afternoon. The geolocations and habitats of our study areas for *M. bivittatus* on San Cristóbal are described in detail elsewhere (Macedonia et al. 2023).

### Bobbing Display Data Collection for *M. habelii*

Bobbing displays are performed by both sexes of Lava Lizards (Carpenter 1966; Clark et al. 2017, 2023), but we restricted our data collection in *M. habelii* to adult males, whose greater boldness and more frequent displaying renders them more easily found and observed than females. (Bobbing display data collection for *M. bivittatus* was closely similar to that for *M. habelii*: see Macedonia et al. 2023). We recorded displays in response to field presentations of lizard robots painted to resemble conspecific adult males. Trials were conducted from 2 March – 12 March 2026 (see Clark et al. 2023, 2026 for details of robot creation and display programming). Subjects’ responses were recorded with a video camera (Panasonic HC-WX970 WiFi camcorder) mounted on a tripod. The “robotic conspecifics” performed three display types: (a) an *M. habelii* signature display, (b) an *M. bivitattus* signature display, and (c) an *M. occipitalis* signature display (see Clark et al. 2015, 2026).

We saved video recordings of subjects’ bobbing responses to our robotic stimuli as MP4 files in QuickTime Player (v10.5, Apple Inc., Cupertino, CA). Recordings were imported into the Vernier Video Analysis program (v3.0; Vernier Science Education, Beaverton, OR, USA), where we gathered frame-by-frame vertical coordinates of head motion by placing the cursor over a subject’s eye and clicking a computer mouse. The vertical head motion coordinates were exported to Microsoft Excel (v16.114, Microsoft Corporation, Redmond, WA) where they were standardized to an amplitude scale of 0-1 (see Macedonia et al 2023 for details) before gathering time (x-axis) and amplitude (y-axis) data. The standardization procedure ensures that all bobbing displays are measured on the same amplitude scale regardless of the distance between the subject and the video camera.

### Quantifying Display Structure

By convention, lizard bobbing displays are visualized as Display Action Pattern (DAP) graphs (Carpenter and Grubitz 1961; Jenssen 1977) that represent the vertical head displacement coordinates in a bobbing display. The display is partitioned into sections, or “units”, in which bob durations, amplitudes, and other variables can be measured (Clark et al. 2015; Macedonia 2019, 2021, 2023). (For a comprehensive list of studies from 1962 through 2023 that have used DAP graphs to illustrate and measure bobbing display variation, see Supplemental Table S1 in Macedonia et al. 2023).

A relevant characteristic of unit-based display analysis is that an increase in display structure complexity often requires an increasing number of variables to quantify that complexity. This structure-measure relationship can pose a problem for statistical comparisons of displays with different numbers of descriptor variables. Fortunately, a Fourier transform-based approach to display analysis avoids this problem, as the same set of measures can be used regardless of display structural complexity (Macedonia et al. 2019, 2021, 2023).

Macedonia et al. (2019) provide a thorough description of the Fourier transform methodology, but we summarize the process here as follows. For each display we use the Fast Fourier Transform (FFT) to compute the Discrete Fourier Transform (DFT) in NumPy (version 1.26.4; Harris et al., 2020). The DFT partitions a display into a series of sinusoidal waves that vary in amplitude and frequency, and the sum of these waves recreates the original display. To exclude spurious noise, we reduce our amplitude threshold to 75% of the mean amplitude. Computing reverse transforms provides a cross-check that the noise filtering has not removed distinctive features of displays. Among the 13 DFT measures that we use, Principal Frequency describes the most prominent trigonometric function underlying display structure (Table 1). Transforms of the displays are further characterized with three sets of additional variables that cover low (0–5 Hz), middle (5–10 Hz), and high (10–15 Hz) frequency ranges (Table 1).

**TABLE 1.**
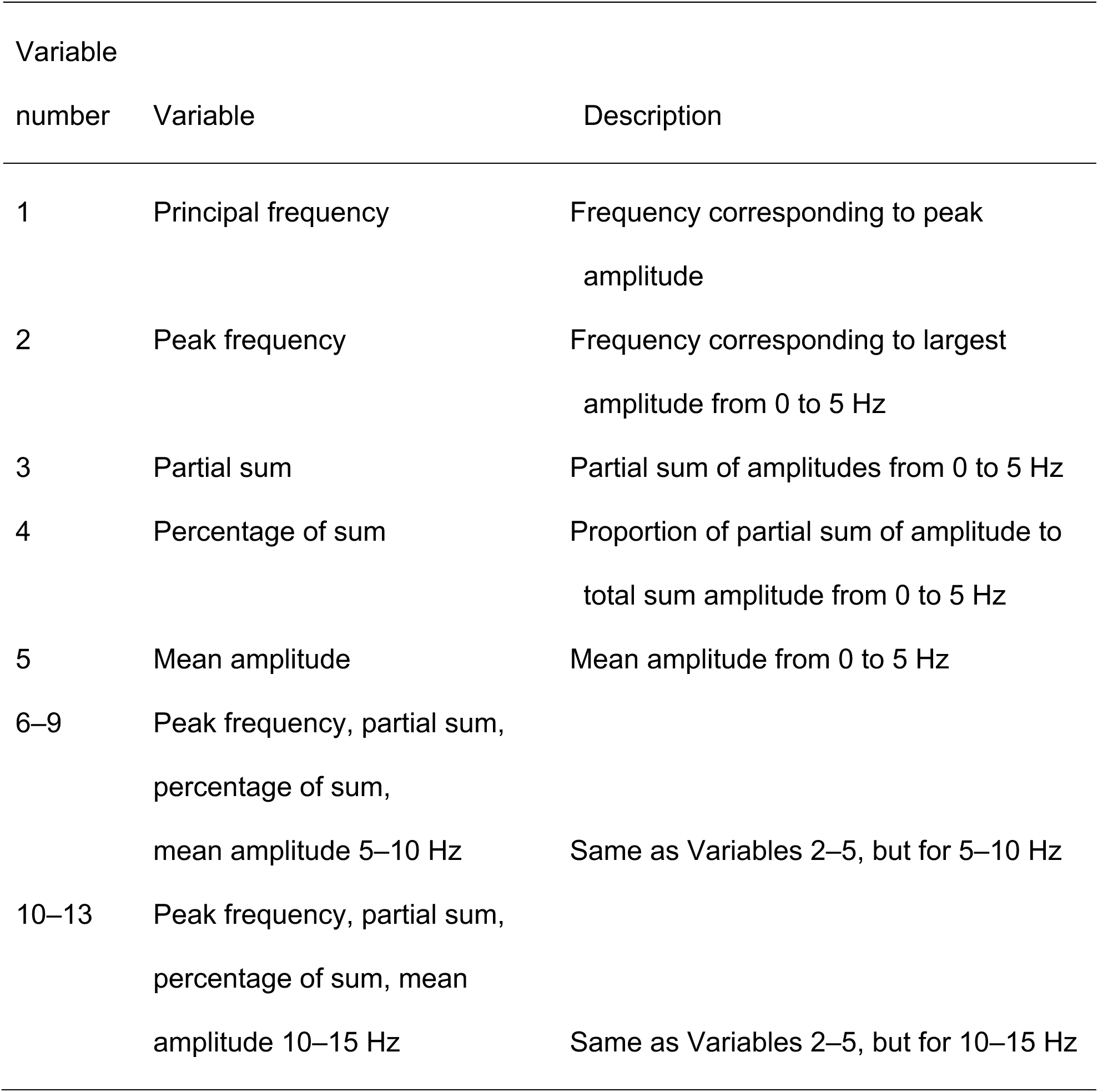
Names and descriptions of the 13 Fourier Transform-based variables used to quantify signature displays in *Microlophus habelii and Microlophus bivitattus*. Table after Macedonia et al. (2019, 2021, and 2023).

| Variable number | Variable | Description |
|---|---|---|
| 1 | Principal frequency | Frequency corresponding to peak amplitude |
| 2 | Peak frequency | Frequency corresponding to largest amplitude from 0 to 5 Hz |
| 3 | Partial sum | Partial sum of amplitudes from 0 to 5 Hz |
| 4 | Percentage of sum | Proportion of partial sum of amplitude to total sum amplitude from 0 to 5 Hz |
| 5 | Mean amplitude | Mean amplitude from 0 to 5 Hz |
| 6–9 | Peak frequency, partial sum, percentage of sum, mean amplitude 5–10 Hz | Same as Variables 2–5, but for 5–10 Hz |
| 10–13 | Peak frequency, partial sum, percentage of sum, mean amplitude 10–15 Hz | Same as Variables 2–5, but for 10–15 Hz |

### Analyzing Display Structure

We followed an analytical process similar to those we have used in recent studies of bobbing display structure (Macedonia et al. 2019, 2021, 2023). After gathering unit-based and Fourier transform-based measurements of displays and volleys, we tested for variable normality and intercorrelations among variables. Several variables exhibited nonnormal distributions, and many were significantly intercorrelated. We therefore used Principal Components Analysis (PCA) in SPSS (v21.0, IBM Inc., Armonk, NY) to reduce our measures to a small number of normally distributed, uncorrelated variables, i.e., the principal components (PCs). For each analysis, the PCs were computed and Varimax rotated to increase their interpretability relative to the original variables. Next, the rotated PCs were entered into a Canonical Discriminant Function analysis (DFA) to determine the accuracy with which displays could be assigned to the correct species i.e., *M. habelii* or *M. bivitattus*. In SPSS, DFA generates two sets of results: an original analysis and a “leave-one-out” cross-validation analysis. In the original analysis, DFA uses all cases (i.e., subjects’ PC scores) to generate the discriminant functions, whereas in cross-validation the functions are generated from all cases except the case being classified. Cross-validation DFAs therefore provide more generalizable results than those of the original analyses, as the display being classified does not contribute to creation of the functions used to classify it.

To compare details of *M. habelii* and *M. bivitattus* signature displays we focused on a feature common to both species: the multiple, rapid bobs that characterize Unit 3 (Figs. 3, 4). We constrained analyses to displays that possessed either three or four Unit 3 bobs, as we had too few displays (from at least one species) with other bob quantities to be viable in DFAs (Fig. 5). We used one mean value per variable per subject as inputs to the PCA-DFA analytical sequence. Twelve variables were used to quantify displays with three Unit 3 bobs, and 17 variables quantified displays with four Unit 3 bobs (Fig. 6). In contrast to signature displays, two-bob displays are structurally very simple and were measured using just five unit-based variables (Fig. 7). The same 13 Fourier transform-based variables (Table 1) were applied in measuring all bobbing displays, regardless of display type or structural complexity. Fisher Exact Tests in the form of a 2 X 2 contingency table were used to test for significance in DFA classification assignments.

**Figure 3.**
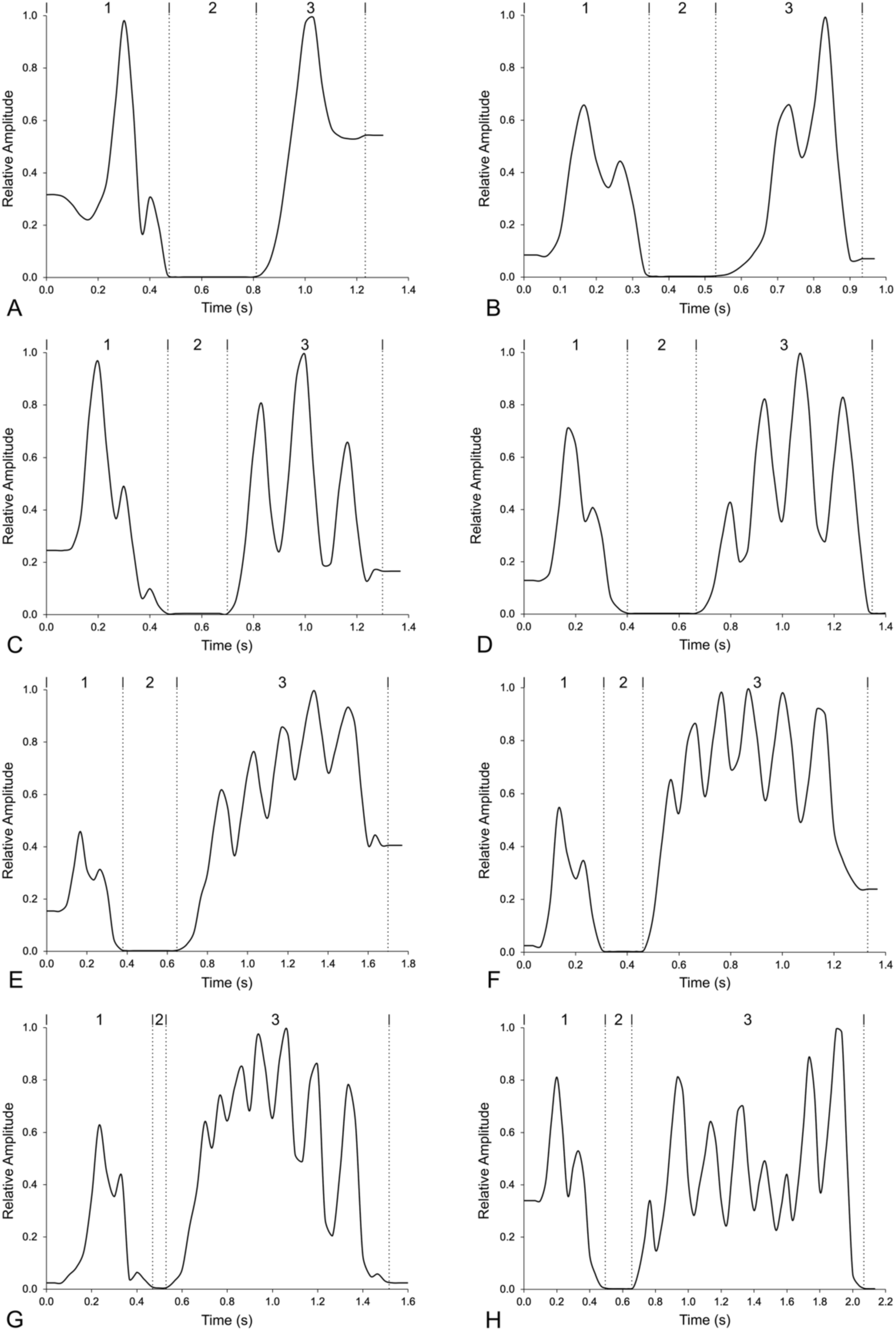
(A-H) Examples of *M. habelii* signature displays containing one to eight Unit 3 bobs.

**Figure 4.**
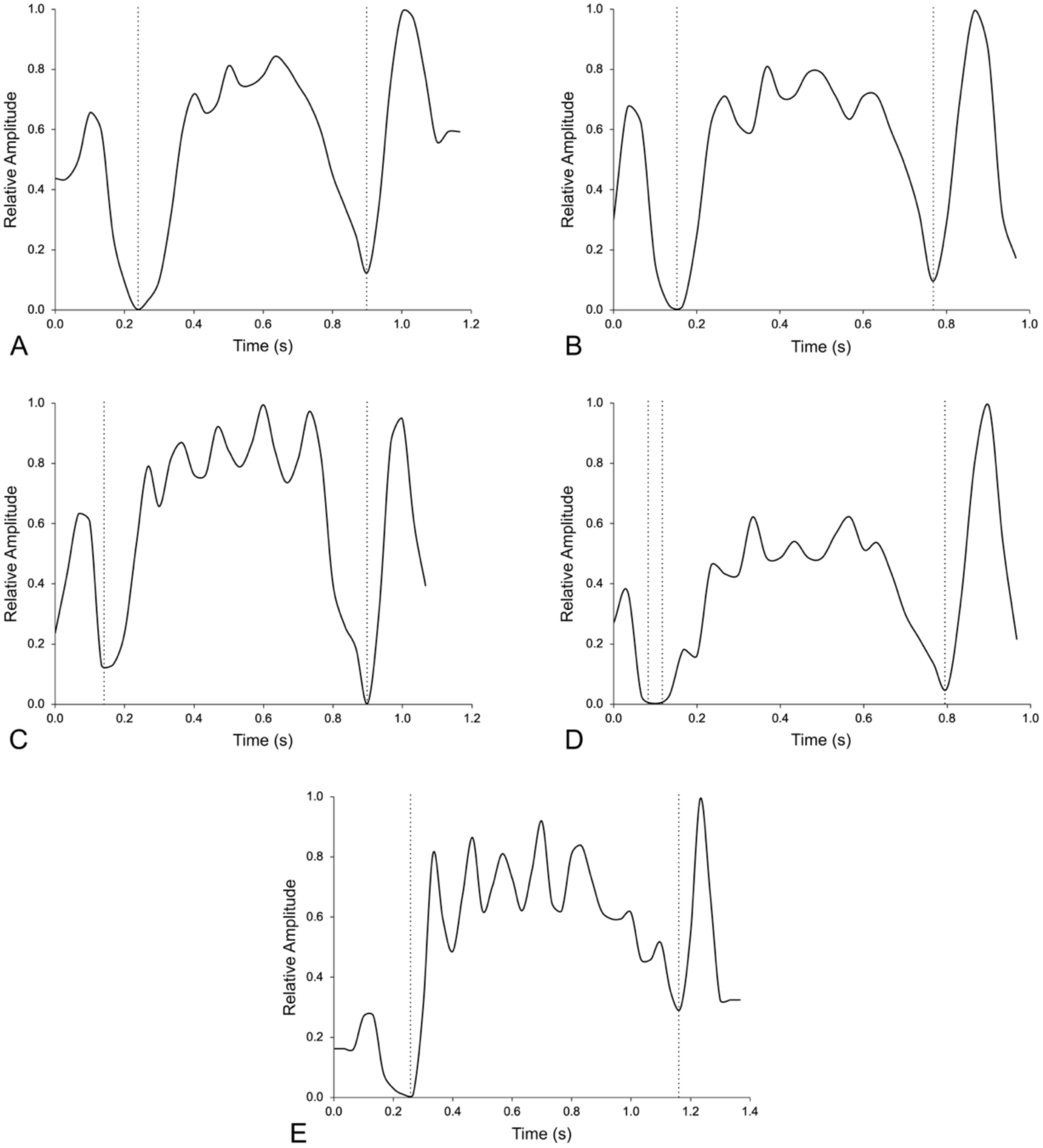
(A-E) Examples of *M. bivitattus* signature displays containing three to seven Unit 3 bobs.

**Figure 5.**
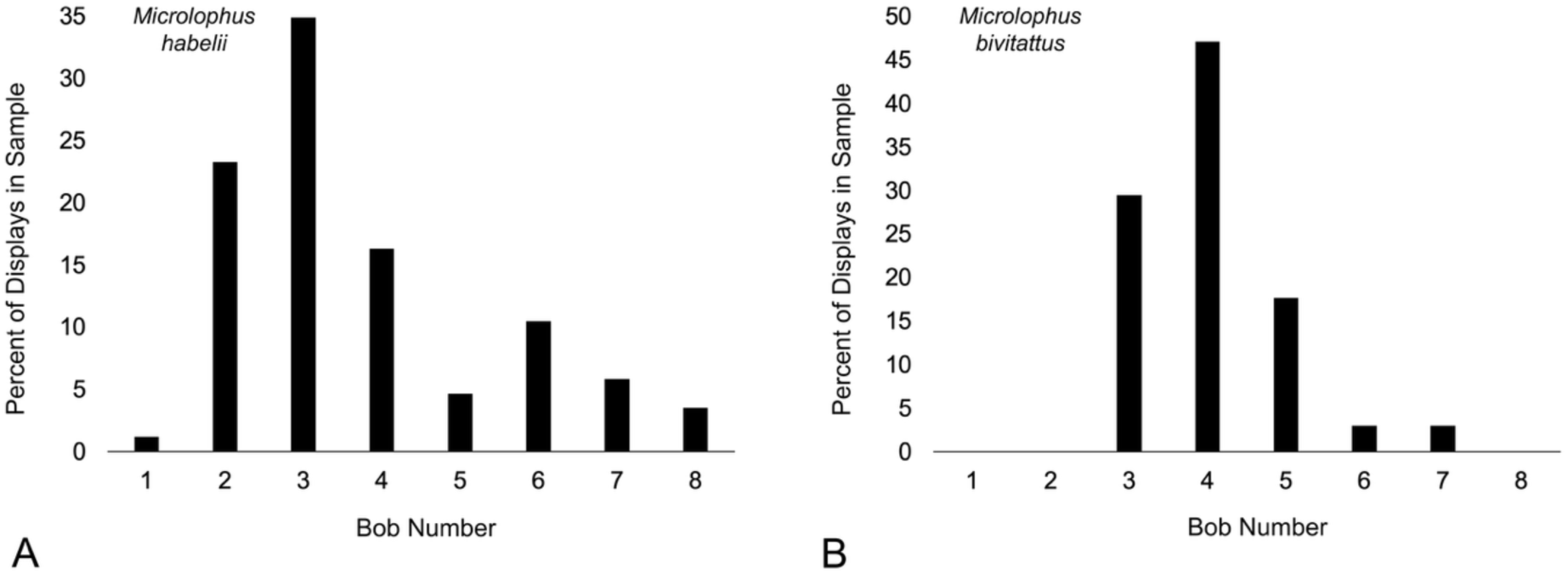
Distribution of the number of Unit 3 bobs in our sample of (A) *M. habelii* displays (*n* = 86) and (B) *M. bivitattus* displays (*n* = 34).

**Figure 6.**
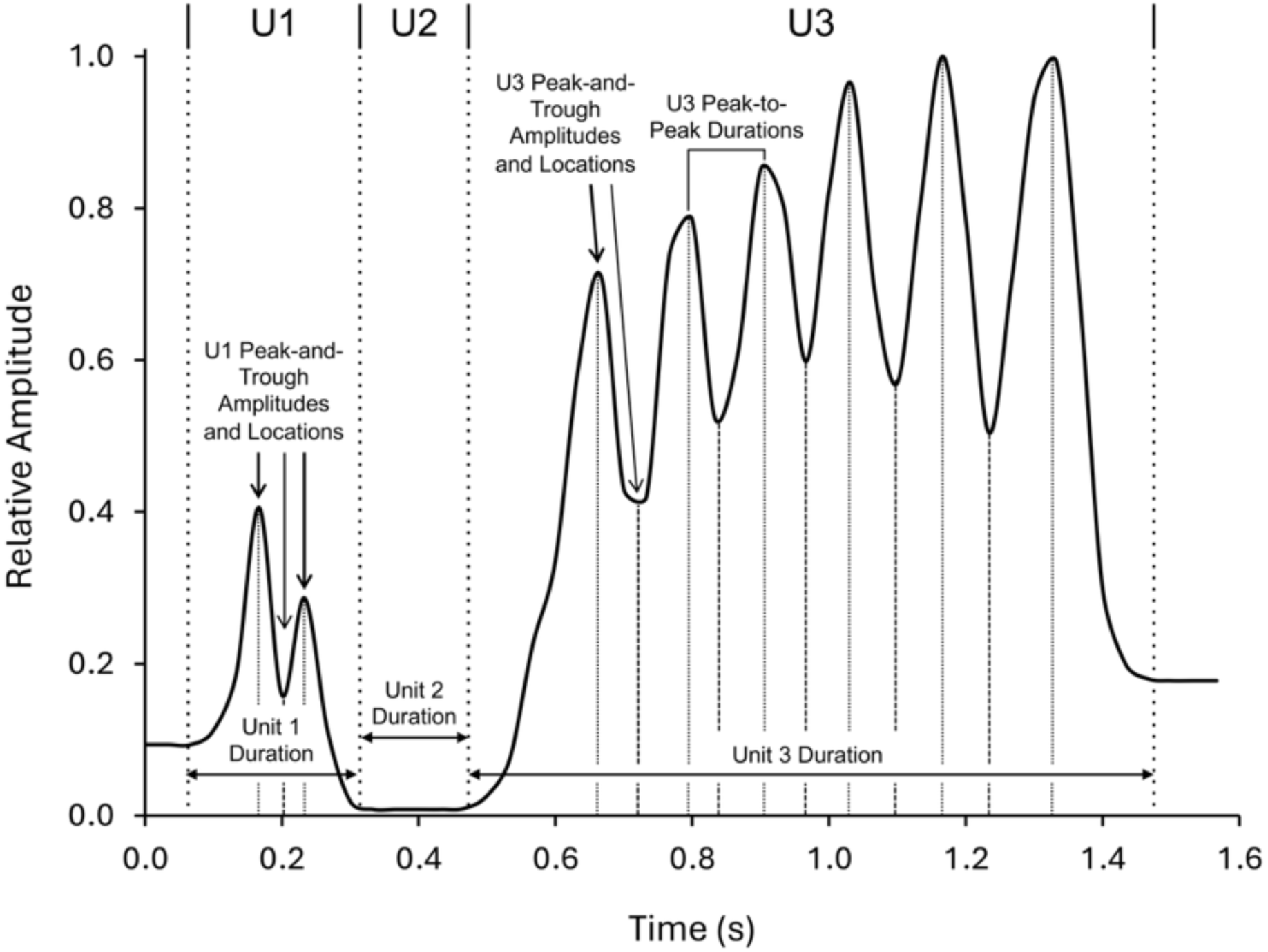
*Microlophus habelii* bobbing display partitioned into three “units”: U1, U2, and U3, for measurements. Display variables include unit durations, bob amplitudes, location in time of each bob peak, amplitude and location of the trough between pairs of bobs, and bob peak-to-peak durations. Display standardized to a scale of 0–1.

**Figure 7.**
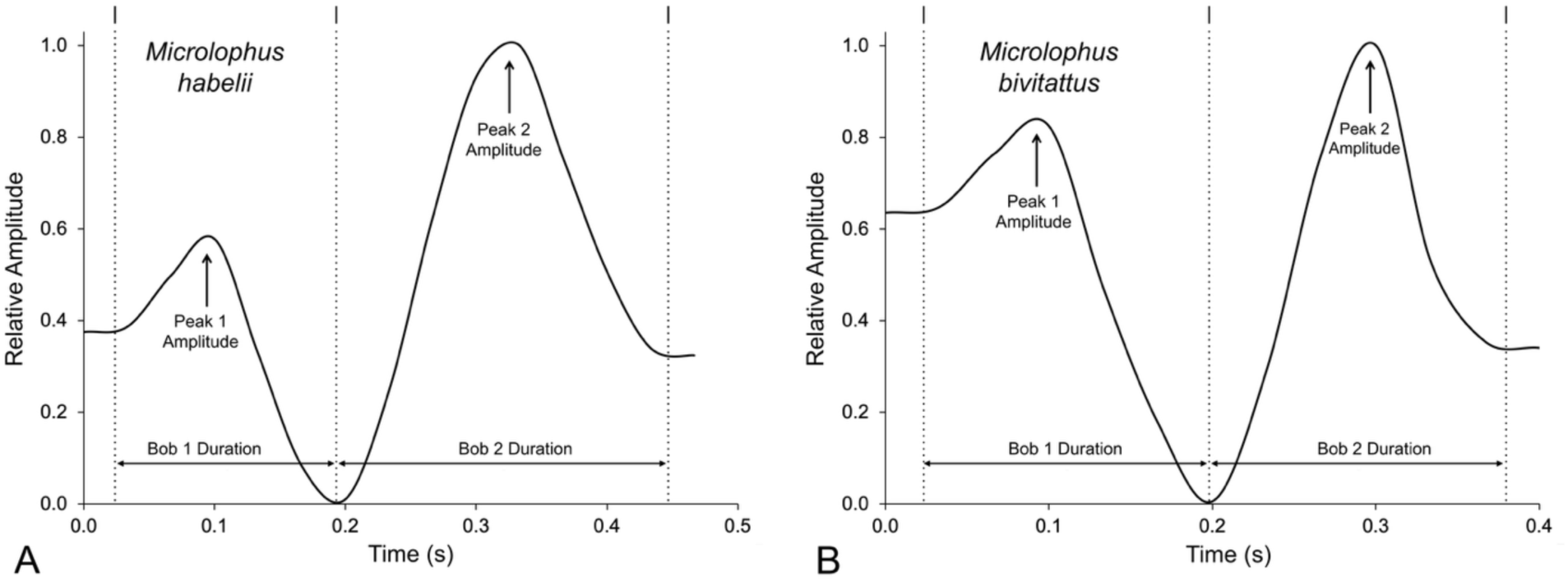
Measurements taken of two-bob displays in (A) *Microlophus habelii* and (B) *M. bivitattus*. Display duration (time elapsed from the start of the first bob to the end of the second bob) also was measured but is not shown in the figure.

## Results

In our *M. habelii* and *M. bivitattus* samples, the number of displays occurring within volleys did not differ between species (*M. habelii*: Median = 3 displays, Range = 2– 6, *n* = 28; *M. bivittatus*: Median = 3 displays, Range = 2–5, *n* = 13; Mann-Whitney U Test: *U* = 171.5, *P* = 0.39; Figs. 1, 2; Supplemental Videos S1, S2). Similarly, inter-display intervals (i.e., pauses between displays) in volleys did not differ in duration between *M. habelii* (Median: 0.53 s; Range: 0.3–0.97 s; *n* = 53) and *M. bivitattus* (Median: 0.5 s; Range: 0.3–0.87 s; *n* = 26; Mann-Whitney U Test: *U* = 606.5, *P* = 0.389). Within signature displays, *M. habelii* revealed substantial variation in the quantity of Unit 3 bobs, which ranged from as few as one bob to as many as eight bobs (Fig. 3). By comparison, *M. bivitattus* exhibited three to seven bobs in Unit 3 of their signature displays (Fig. 4). Within volleys of both species, the number of Unit 3 bobs usually was greatest in the first display (Figs. 1, 2). Among the descriptive statistics calculated for signature displays, most variables met Barlow’s (1977) criterion for highly stereotyped behavior by having coefficients of variation (CV’s) ≤ 35%. Specifically, in both *M. habelii* (Supplemental Table S1) and *M. bivitattus* (Supplemental Table S2) 94% of variables (44 of 47 of variables and 30 of 32 variables, respectively) exhibited CV’s ≤ 35%.

Based on the sister-group relationship of *M. habelii* and *M. bivitattus* (Kizirian et al. 2004; Benavides et al. 2009), Macedonia et al. (2019) predicted that *M. habelii* would possess two-bob displays in addition to signature displays. Field experiments (Clark et al. 2026) confirmed the two-bob display prediction and verified that *M. habelii* restricts performance of this display to the same context as *M. bivitattus*: immediately prior to short-distance locomotion (Videos S3, S4). Results also revealed that the two-bob display is highly stereotyped: all five unit-based variables exhibited CV’s ≤ 35% in both species (Supplemental Table S3).

### Signature Display Structure: Multivariate Analyses

#### Display Unit 3 with 3 bobs

A PCA on 12 unit-based measures of signature displays from 13 *M. habelii* and 8 *M. bivitattus* males produced 3 PCs with Eigenvalues > 1.0. Together, the three PCs explained over 84% of the variance in the data (Supplemental Table S4). Principal Component 1 accounted for nearly 57% of that variance and was most heavily weighted on the time-locations of Unit 3 bob peaks and troughs (Supplemental Table S5). Principal Component 1 also was the strongest contributor to the single discriminant function, as evidenced by a small Wilk’s lambda value, a large F-statistic, and a highly significant *P*-value (Supplemental Table S6). The discriminant function produced 100% correct classification of signature displays from 13 *M. habelii* and 8 *M. bivitattus* males (Fisher Exact Test: *P* < 0.00001; Table 2). Results of the cross-validation analysis were identical to those of the original analysis (Table 2).

**TABLE 2.** Results of a discriminant function analysis (DFA) on 3 principal components (PCs) derived from 12 unit-based measures (Table S2) of Unit 3 in signature displays. Thirteen male *M. habelii* and 8 male *M. bivitattus* contributed a mean value to each measure and only displays in which Unit 3 exhibited 3 bobs were included. In the Original analysis, all cases were used to derive the discriminant functions. In the Cross-Validated analysis, the case being classified was not used in deriving the functions that classified it. Number and percent of correct display assignments in bold text.

| Original analysis<sup>a</sup> | Predicted group membership |  |  |  |
| Species | *M. habelii* | *M. bivitattus* | Total | *P* |
|---|---|---|---|---|
| *M. habelii* | **13 (100.0%)** | 0 (0.0%) | 13 (100%) |  |
| *M. bivitattus* | 0 (0.0%) | **8 (100.0%)** | 8 (100%) | < 0.00001 |
| Cross-Validated<sup>b</sup> | Predicted group membership |  |  |  |
| Species | *M. habelii* | *M. bivitattus* | Total | *P* |
| *M. habelii* | **13 (100.0%)** | 0 (0.0%) | 13 (100%) |  |
| *M. bivitattus* | 0 (0.0%) | **8 (100.0%)** | 8 (100%) | < 0.00001 |

<sup>a</sup> 100.0% of cases in the original analysis were classified correctly to population.
<sup>b</sup> 100.0% of cross-validated cases were classified correctly to population.

A PCA conducted on our 13 Fourier transform-based measures of the same signature displays (i.e., three bobs in Unit 3) generated 4 PCs with Eigenvalues > 1.0 (Supplemental Table S7). Together these PCs explained ≈ 84% of the variation in the data – a quantity virtually the same as that obtained using a unit-based approach. Principal Component 1, which accounted for about 41% of the variance, was most heavily weighted largely on mid-range (5-10 Hz) variables (Supplemental Table S8). A DFA on the 4 PCs produced 100% classification success for the 21 signature displays (Fisher Exact Test: *P* < 0.00001; Table 3), although only PC1 contributed significantly to the discriminant function (Supplemental Table S9). The cross-validation analysis was slightly less accurate in display assignments (90.5% correct classification) compared to the original analysis, with the display of one subject in each species being misassigned to the other species (Fisher Exact Test: *P* < 0.00001; Table 3).

**TABLE 3.** Results of a discriminant function analysis (DFA) on 3 principal components (PCs) derived from 13 Fourier transform-based measures (Table S5) of Unit 3 in signature displays. Thirteen male *M. habelii* and 8 male *M. bivitattus* contributed a mean value to each measure and only displays in which Unit 3 exhibited 3 bobs were included. Legend as in Table 2.

| Original analysis<sup>a</sup> | Predicted group membership |  |  |  |
| Species | *M. habelii* | *M. bivitattus* | Total | *P* |
|---|---|---|---|---|
| *M. habelii* | **13 (100.0%)** | 0 (0.0%) | 13 (100%) |  |
| *M. bivitattus* | 0 (0.0%) | **8 (100.0%)** | 8 (100%) | < 0.00001 |
| Cross-Validated<sup>b</sup> | Predicted group membership |  |  |  |
| Species | *M. habelii* | *M. bivitattus* | Total | *P* |
| *M. habelii* | **12 (92.3%)** | 1 (7.7%) | 13 (100%) |  |
| *M. bivitattus* | 1 (12.5%) | **7 (87.5%)** | 8 (100%) | < 0.00001 |

<sup>a</sup> 100.0% of cases in the original analysis were classified correctly to population.
<sup>b</sup> 90.5% of cross-validated cases were classified correctly to population.

#### Display Unit 3 with 4 bobs

For our sample in which signature display Unit 3 possessed 4 bobs, a PCA on 17 unit-based variables produced 3 PCs that explained over 85% of the data variance (Supplemental Table S10). Principal Component 1 accounted for over 63% of that variance and was most heavily weighted on trough amplitudes as well as the time-locations of Unit 3 peaks and troughs (Supplemental Table S11). Principal Component 1 and PC2 both contributed significantly to the single discriminant function, with PC2 exhibiting the largest *F*-value and lowest *P*-value (Supplemental Table S12). The DFA correctly classified 100% of the 16 signature displays (7 from *M. habelii* and 9 from *M. bivitattus*), both in the original and in the cross-validated analyses (Fisher Exact Test: *P* < 0.0001; Table 4).

**TABLE 4.** Results of a discriminant function analysis (DFA) on 3 principal components (PCs) derived from 17 unit-based measures (Table S8) of Unit 3 in signature displays. Seven male *M. habelii* and nine male *M. bivitattus* contributed a mean value to each measure and only displays in which Unit 3 exhibited 4 bobs were included in the analysis. Legend as in Table 2.

| Original analysis<sup>a</sup> | Predicted group membership |  |  |  |
| Species | *M. habelii* | *M. bivitattus* | Total | *P* |
|---|---|---|---|---|
| *M. habelii* | **7 (100.0%)** | 0 (0.0%) | 7 (100%) |  |
| *M. bivitattus* | 0 (0.0%) | **9 (100.0%)** | 9 (100%) | < 0.0001 |
| Cross-validated<sup>b</sup> | Predicted group membership |  |  |  |
| Species | *M. habelii* | *M. bivitattus* | Total | *P* |
| *M. habelii* | **7 (100.0%)** | 0 (0.0%) | 7 (100%) |  |
| *M. bivitattus* | 0 (0.0%) | **9 (100.0%)** | 9 (100%) | < 0.0001 |

<sup>a</sup> 100.0% of cases in the original analysis were classified correctly to population.
<sup>b</sup> 100.0% of cross-validated cases were classified correctly to population.

A PCA conducted on the 13 Fourier transform-based measures of the same signature displays (i.e., four bobs in Unit 3) generated four PCs with Eigenvalues > 1.0 (Supplemental Table S13). Together the 4 PCs accounted for nearly 85% of the data variance, with PC1 explaining almost 30% of that variation (Supplemental Table S13). Factor loading weightings (Supplemental Table S14) were similar to those of the signature display analysis with three Unit 3 bobs (Supplemental Table S14) in being most heavily weighted on high and middle frequency variables, and PC1 was the only significant contributor to the discriminant function (Supplemental Table S15). In the original analysis, the discriminant function classified all but one of the 16 signature displays to the correct species (93.8% of cases, Fisher Exact Test: *P* < 0.001). The cross-validation analysis fared somewhat less well, where three of nine *M. bivitattus* displays were assigned to *M. habelii*. Nevertheless, with 13 of 16 cases being assigned correctly to species (81.3%), cross-validation results were significant (Fisher Exact Test: *P* < 0.05).

### Two-Bob Display Structure: Multivariate Analyses

A PCA on 5 unit-based measures of two-bob displays from six *M. habelii* and six *M. bivitattus* males produced 2 PCs with Eigenvalues > 1.0. Principal Component 1 accounted for 44% of the data variance, and together with PC2 accounted for 76% of the variance (Supplemental Table S16). Whereas PC1 was weighted exclusively on bob and display durations, PC2 was weighted on bob amplitudes (Supplemental Table S17). Only PC1 contributed significantly to the single discriminant function (Supplemental Table S18), which correctly assigned 10 of 12 (83.3%) displays in the original analysis, misclassifying one display of each species (0.05 < *P* < 0.1, Table 6). By comparison cross-validation results were much weaker, with correct classification (58.3%) being one display above random assignment (P > 0.05, Table 6).

**TABLE 5.**
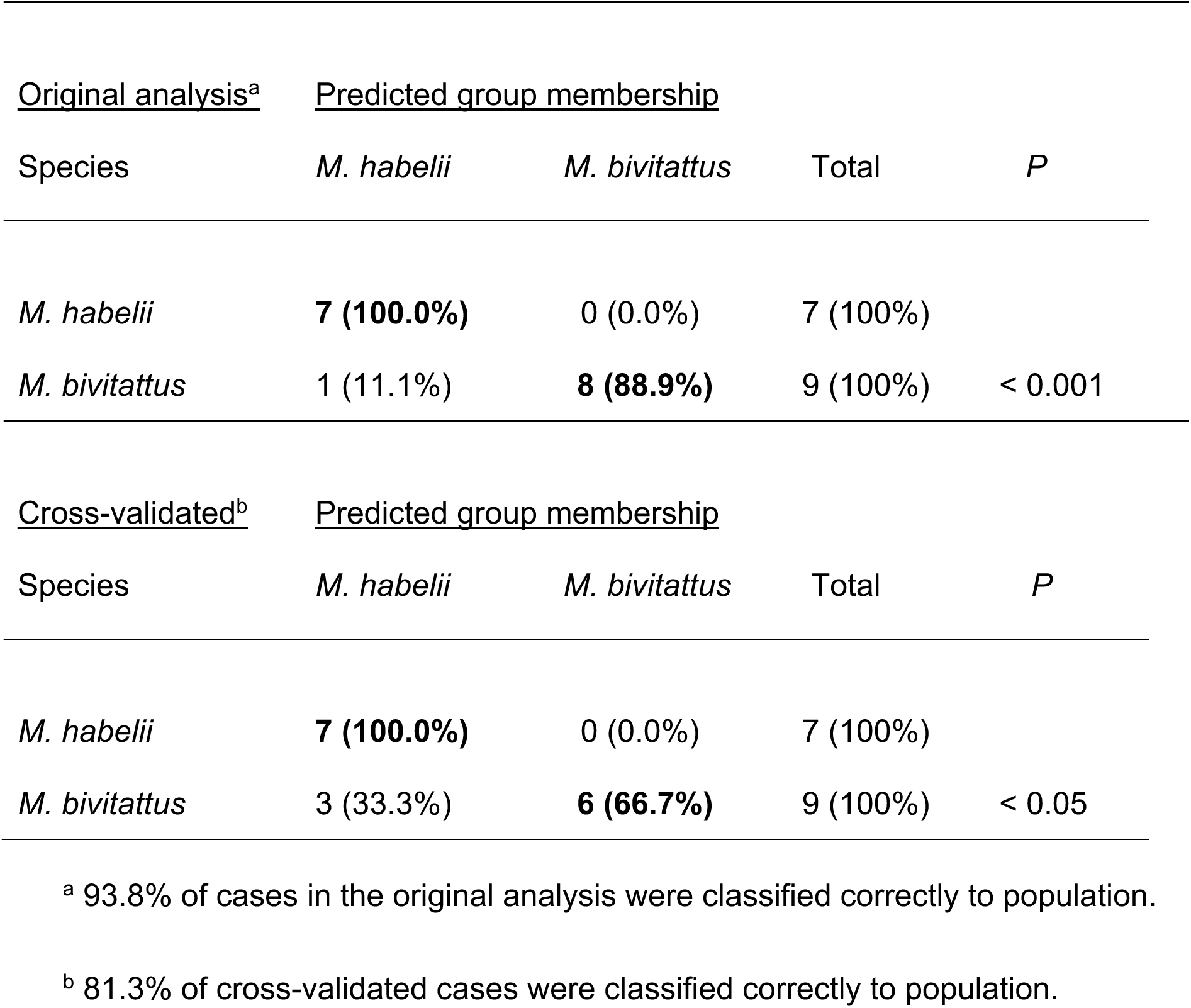
Results of a discriminant function analysis (DFA) on 4 principal components (PCs) derived from 13 Fourier transform-based measures (Table S11) of Unit 3 in signature displays. Seven male *M. habelii* and nine male *M. bivitattus* contributed a mean value to each measure and only displays in which Unit 3 exhibited 4 bobs were included in the analysis. Legend as in Table 2.

**TABLE 6.** Results of a discriminant function analysis (DFA) on 2 principal components (PCs) derived from 5 unit-based measures (Table S14) of two-bob displays. Six male *M. habelii* and six male *M. bivitattus* contributed a mean value to each measure. Legend as in Table 2.

| Original analysis<sup>a</sup> | Predicted group membership |  |  |  |
| Species | *M. habelii* | *M. bivitattus* | Total | *P* |
|---|---|---|---|---|
| *M. habelii* | **5 (83.3%)** | 1 (16.7%) | 6 (100%) |  |
| *M. bivitattus* | 1 (16.7%) | **5 (83.3%)** | 6 (100%) | 0.05 > *P* < 0.1 |
| Cross-validated<sup>b</sup> | Predicted group membership |  |  |  |
| Species | *M. habelii* | *M. bivitattus* | Total | *P* |
| *M. habelii* | **3 (50.0%)** | 3 (50.0%) | 6 (100%) |  |
| *M. bivitattus* | 2 (33.3%) | **4 (66.7%)** | 6 (100%) | > 0.05 |

<sup>a</sup> 83.3% of cases in the original analysis were classified correctly to population.
<sup>b</sup> 58.3% of cross-validated cases were classified correctly to population.

Finally, a PCA on our 13 Fourier transform-based measures of the same 12 two-bob displays generated 3 PCs that together explained 92.2% of the data variance (Supplemental Table S19). Principal Component 1 accounted for over 41% of that variance and was heavily weighted on high-frequency (10-15 Hz) variables and Principal Frequency (Supplemental Table S20). A DFA on the 3 PCs produced very similar results to those obtained with unit-based variables. Only PC1 contributed significantly to the discriminant function (Supplemental Table S21), which again assigned 10 of 12 (83.3%) displays in the original analysis to the correct species (0.05 < *P* < 0.1, Table 7). Cross-classification results, however, did not differ from random assignment (75% correct classification, *P* > 0.05; Table 7).

**TABLE 7.** Results of a discriminant function analysis (DFA) on 3 principal components (PCs) derived from 13 Fourier Transform-based measures (Table S17) of two-bob displays. Six male *M. habelii* and six male *M. bivitattus* contributed a mean value to each measure. Legend as in Table 2.

| Original analysis<sup>a</sup> | Predicted group membership |  |  |  |
| Species | *M. habelii* | *M. bivitattus* | Total | *P* |
|---|---|---|---|---|
| *M. habelii* | **6 (100.0%)** | 0 (0.0%) | 6 (100%) |  |
| *M. bivitattus* | 2 (33.3%) | **4 (66.7%)** | 6 (100%) | 0.05 < *P* < 0.1 |
| Cross-validated<sup>b</sup> | Predicted group membership |  |  |  |
| Species | *M. habelii* | *M. bivitattus* | Total | *P* |
| *M. habelii* | **5 (83.3%)** | 1 (16.7%) | 6 (100%) |  |
| *M. bivitattus* | 2 (33.3%) | **4 (66.7%)** | 6 (100%) | > 0.05 |

<sup>a</sup> 83.3% of cases in the original analysis were classified correctly to population.
<sup>b</sup> 75.0% of cross-validated cases were classified correctly to population.

## Discussion

Species-specific “signature” bobbing displays provide a reliable mechanism for species recognition and are particularly useful when failure to discriminate conspecifics from heterospecifics can carry a large cost (e.g., loss of reproductive effort, unnecessary risk of injury). Accordingly, conspecific display recognition (CDR) is anticipated to be strong among sympatric congeners that are similar in physical appearance. Although sexual selection has been shown to drive display structure divergence among sympatric congeners, such differentiation also occurs among related species that have evolved in geographic isolation. The Galápagos Lava Lizards (*Microlophus*) have evolved in isolation from congeners, yet each species possesses a uniquely structured signature display. Excluding *M. indefatigabilis* and *M. albemarlensis*, which likely experienced secondary contact during Pleistocene sea level minima, it is improbable that Lava Lizards have been under selection for conspecific display recognition. Thus, in the present study we predicted that we would fail to find evidence of CDR in *M. habelii* – a prediction supported by the results of our robot experiments (Clark et al, 2026). We wish to point out that predicting the absence of CDR is not a case of “asserting the null hypothesis”, as we have shown previously for three *Microlophus* species that our methodology reveals CDR if it is present (Clark et al. 2015; Macedonia et al. 2019).

### Species Specificity in Lava Lizard Bobbing Displays

Galápagos Lava Lizards exhibit sufficient specificity in their signature displays for each species to be identified from a display action pattern (DAP) graph (Carpenter 1966; Clark et al. 2015; Macedonia et al. 2019). In the present study we found that, despite being similar in structure, signature displays of *M. habelii* were readily distinguished from those of *M. bivittatus* in nearly all the DFAs conducted, regardless of measurement type (unit-based versus Fourier-transform-based) or number of Unit 3 bobs included in the analysis (3 bobs versus 4 bobs; Supplemental Table S22).

By comparison, cross-validation DFAs revealed that species specificity was substantially weaker in two-bob displays than in signature displays. The lower degree of species specificity in the two-bob display likely arises from its simplistic structure, as well as loss in statistical power due to small sample sizes. As our 13 DFT variables produced similar results to the 5 unit-based variables in two-bob DFAs, the quantity and type of measure seems to have had little effect on the DFA outcomes (Supplemental Table S22).

### Stereotypy in Lava Lizard Bobbing Displays

A unit-based comparative analysis of *M. habelii* and *M. bivitattus* signature and two-bob displays revealed strong structural stereotypy in both display types for both species. Of the 79 unit-based signature display variables that were measured for descriptive statistics (*M. habelii* – 47 variables: Table S1; *M. bivitattus* – 32 variables: Table S2), 94% of those measures in each species met Barlow’s (1977) criterion for highly stereotyped behavior in having CVs below 35%. In addition, although only 5 unit-based variables were used to measure two-bob displays, each of those variables met Barlow’s criterion for both species. While striking, this marked degree of stereotypy is not unusual in Lava Lizards. For example, Macedonia et al. (2019) found that signature display CVs in four Lava Lizard species ranged from 82-100%, although far fewer variables were used to describe displays than in the present study. In sum, signature display structure exhibits surprisingly low intraspecific variability despite Lava Lizard species having evolved in allopatry for hundreds of thousands to millions of years.

### Comparisons with Previous Studies of *M. habelii* and *M. bivittatus* Display Structure

Prior to the Lava Lizard display structure analyses of Macedonia et al. (2019), the only published depictions of *M. habelii* and *M. bivittatus* signature displays were by Carpenter (1966). Carpenter illustrated a volley of signature displays for each Lava Lizard species and distinct population recognized at the time. The displays in these volleys were idealized and showed no within-volley variation, as Carpenter’s focus was to highlight interspecific and inter-island differences in display structure. In his illustration (Fig. 1 in Carpenter, 1966), *M. habelii* signature displays comprised three consecutive units: a double bob, a pause, and a triple bob. Our results showed that *M. habelii* Unit 3 contained between one and eight bobs, although displays with three bobs were the most common and represented ∼35% of our sample (Fig. 5a). Thus, our findings for *M. habelii* are closely similar to those of Carpenter (1966) in terms of modal display structure.

For *M. bivittatus*, Carpenter’s DAP diagram again was shown as having three consecutive units: a single bob followed by a triple bob and then by another single bob. Notably, there were no pauses between any of the bobs. By comparison, although we found that overall structure of *M. bivittatus* signature displays was the same as that described by Carpenter (i.e., single bob, multiple bobs, single bob), a pause often occurred between the initial bob and the multiple bobs that followed. In addition, the central portion of the display (our Unit 3) exhibited from three to seven bobs, with four bobs being the mode (∼47% of displays) and three bobs being second-most common (∼29% of displays: Fig. 5b). In sum, when compared to Carpenter’s (1966) seminal work, our results revealed slightly more similarities in the structure of *M. habelii* signature displays than in *M. bivitattus* signature displays.

### Evolution of *M. habelii* Signature Display Structure

Evidence from DNA-based phylogeny reconstruction is consistent with an event in which ancestral *M. bivittatus* was carried on the Humbolt Current from San Cristóbal to Marchena approximately 0.4 MYA (Kizirian et al. 2004; Benavides et al. 2009). The strong similarity between the signature displays of *M. bivittatus* and *M. habelii* allow for a speculative transitional state in display structure between these two species’ displays, where only the most minimal modifications are required (Fig. 8). We note, however, that the hypothetical transition state in Unit 1 from a single bob (*M. bivittatus*) to a double bob (*M. habelii*) still appears in some *M. habelii* signature displays (Fig. 1a, third display), as does a single Unit 1 bob (Fig. 1c, first two displays).

**Figure 8.**
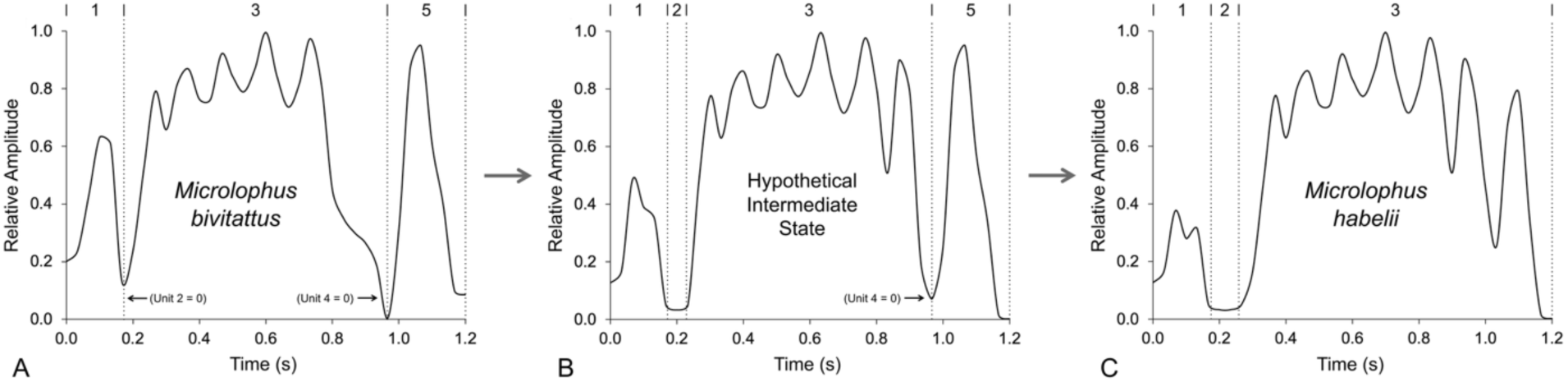
Hypothetical evolution of *M. habelii* signature display structure via an intermediate state following separation from an ancestral *M. bivitattus* population ∼0.4 MYA (see Benavides 2009). In this scenario, Unit 1 transforms from a single bob in (A) *M. bivittatus* to a double bob in (C) *M. habelii* via a (B) transitional state – a state still retained within the variation of *M. habelii* signature displays. In addition, Unit 5 in the *M. bivittatus* display becomes decreasingly distinct from Unit 3 until merging with it as the final bob of the *M. habelii* display.

## Future Directions

Much remains to be learned about the motion (and color) displays of the Galápagos Lava Lizards. Goals for our future research include the following. First, we plan to test for the presence of CDR in the Española Lava Lizard, *M. delanonis*, which is the founding member of the Western Radiation, and which is separated from the rest of the clade by ∼2.2 MY (Benavides et al. 2009). Second, we aim to determine if the two-bob display is present in *M. delanonis*. As this display type appears to be restricted to the Eastern Radiation of Lava Lizards, we predict that *M. delanonis* will not perform two-bob displays. Last, we plan to explore the importance of red nuptial color location (e.g., anterior versus posterior body) and coverage in adult female *M. delanonis* by manipulating that coloration on 3D-printed robotic models. Based on results of an analogous experiment with *M. bivittatus* (Clark et al. 2017), we predict that typical positioning and extent of red nuptial color in robotic *M. delanonis* females (i.e., head and anterior torso) will elicit responses from males that are stronger than those evoked by the absence of nuptial color and by “supernormal” nuptial coloration (e.g., entirely red female). Such experiments will contribute to our growing knowledge of Lava Lizard displays and their evolutionary underpinnings.

## Acknowledgments

We conducted our study under research permit No. PC-54-25, granted by the Galápagos National Park GNP. Animals were studied in accordance with the Alma College IACUC standards protocol number 20291108. We would like to thank to Debora Rojas, of the GNP, for her support in the fieldwork. We are grateful to the Galapagos Science Center for administrative and logistical support, and especially Gabriela Bautista, Jessenia Sotamba, Anita Carrión, and J. P. Muñoz. All authors of this study observed guidelines and regulations as specified in the ASIH-HL-SSAR Guidelines for Use of Live Amphibians and Reptiles in Field Research. No animals were harmed or collected for this study.

---

**TABLE S1.** Unit-based descriptive statistics for *Microlophus habelii* signature displays. Each subject contributed one mean value to each measurement variable. Abbreviations: U = Unit, SD = standard deviation, Dur = duration, Loc = time-location in the display of the measure indicated, Amp: amplitude standardized on a scale of 0 to 1, Peak and Trough: largest and smallest amplitude of the variable indicated, respectively. CVs with values ≤ 35% fulfill Barlow’s (1977) criterion of highly stereotyped behavior patterns. *n* = number of subjects.

| Variable | Mean | SD | Median | Range | CV (%) | *n* |
|---|---|---|---|---|---|---|
| Unit1Dur | 0.283 | 0.031 | 0.275 | 0.222-0.346 | 11.024 | 21 |
| Unit2Dur | 0.225 | 0.055 | 0.215 | 0.128–0.333 | 24.334 | 21 |
| Unit3Dur | 0.635 | 0.205 | 0.581 | 0.350–0.333 | 32.237 | 21 |
| Units1-3Dur | 1.152 | 0.172 | 1.136 | 0.883–1.550 | 14.884 | 21 |
| U1Peak1Loc | 0.134 | 0.033 | 0.133 | 0.083–0.187 | 24.546 | 21 |
| U1Peak1Amp | 0.636 | 0.121 | 0.610 | 0.491–0.921 | 18.967 | 21 |
| U1Trough1Loc | 0.200 | 0.036 | 0.200 | 0.134–0.273 | 18.257 | 21 |
| U1Trough1Amp | 0.303 | 0.063 | 0.312 | 0.191–0.434 | 20.709 | 21 |
| U1Peak2Loc | 0.248 | 0.036 | 0.234 | 0.199–0.434 | 14.385 | 21 |
| U1Peak2Amp | 0.384 | 0.066 | 0.360 | 0.306–0.527 | 17.274 | 21 |
| U3Peak1Loc | 0.738 | 0.059 | 0.745 | 0.593–0.833 | 7.945 | 21 |
| U3Peak1Amp | 0.708 | 0.124 | 0.740 | 0.486–1.000 | 17.479 | 21 |
| U3Trough1Loc | 0.787 | 0.059 | 0.800 | 0.640–0.867 | 7.517 | 21 |
| U3Trough1Amp | 0.443 | 0.105 | 0.437 | 0.280–0.624 | 23.699 | 21 |
| U3Peak2Loc | 0.868 | 0.066 | 0.880 | 0.707–0.967 | 7.614 | 21 |
| U3Peak2Amp | 0.933 | 0.071 | 0.956 | 0.740–1.000 | 7.658 | 21 |
| U3Trough2Loc | 0.916 | 0.084 | 0.925 | 0.753–1.033 | 9.204 | 16 |
| U3Trough2Amp | 0.418 | 0.128 | 0.400 | 0.240–0.684 | 30.592 | 16 |
| U3Peak3Loc | 0.999 | 0.091 | 1.008 | 0.833–1.133 | 9.067 | 16 |
| U3Peak3Amp | 0.828 | 0.162 | 0.859 | 0.400–1.000 | 19.533 | 16 |
| U3Trough3Loc | 1.022 | 0.119 | 1.067 | 0.844–1.178 | 11.611 | 11 |
| U3Trough3Amp | 0.422 | 0.180 | 0.456 | 0.170–0.678 | 42.699 | 11 |
| U3Peak4Loc | 1.097 | 0.128 | 1.133 | 0.911–1.289 | 11.674 | 11 |
| U3 Peak 4 Amp | 0.893 | 0.080 | 0.893 | 0.735–1.000 | 8.994 | 11 |
| U3Trough4Loc | 1.124 | 0.163 | 1.117 | 0.947–1.334 | 14.544 | 8 |
| U3Trough4Amp | 0.476 | 0.180 | 0.534 | 0.181–0.662 | 37.887 | 8 |
| U3Peak5Loc | 1.194 | 0.179 | 1.184 | 0.984–1.400 | 14.961 | 8 |
| U3Peak5Amp | 0.871 | 0.131 | 0.912 | 0.638–0.998 | 15.075 | 8 |
| U3Trough5Loc | 1.272 | 0.199 | 1.367 | 1.013–1.478 | 15.645 | 7 |
| U3Trough5Amp | 0.498 | 0.174 | 0.528 | 0.215–0.734 | 34.850 | 7 |
| U3Peak6Loc | 1.351 | 0.218 | 1.450 | 1.050–1.578 | 16.107 | 7 |
| U3Peak6Amp | 0.849 | 0.159 | 0.909 | 0.518–1.000 | 18.708 | 7 |
| U3Trough6Loc | 1.354 | 0.164 | 1.275 | 1.267–1.600 | 12.104 | 4 |
| U3Trough6Amp | 0.336 | 0.199 | 0.284 | 0.170–0.608 | 59.170 | 4 |
| U3Peak7Loc | 1.421 | 0.175 | 1.333 | 1.333–1.683 | 12.313 | 4 |
| U3Peak7Amp | 0.790 | 0.086 | 0.790 | 0.685–0.894 | 10.857 | 4 |
| U3Trough7Loc | 1.800 | n/a | 1.800 | n/a | n/a | 1 |
| U3Trough7Amp | 0.377 | n/a | 0.377 | n/a | n/a | 1 |
| U3Peak8Loc | 1.900 | n/a | 1.900 | n/a | n/a | 1 |
| U3Peak8Amp | 0.995 | n/a | 0.995 | n/a | n/a | 1 |
| U3Peak1-2Dur | 0.137 | 0.022 | 0.134 | 0.092–0.179 | 15.821 | 21 |
| U3Peak2-3Dur | 0.149 | 0.028 | 0.150 | 0.100–0.204 | 18.580 | 16 |
| U3Peak3-4Dur | 0.147 | 0.033 | 0.134 | 0.111–0.209 | 22.580 | 11 |
| U3Peak4-5Dur | 0.137 | 0.018 | 0.133 | 0.111–0.167 | 13.426 | 8 |
| U3Peak5-6Dur | 0.145 | 0.016 | 0.134 | 0.133–0.167 | 10.973 | 7 |
| U3Peak6-7Dur | 0.129 | 0.008 | 0.133 | 0.117–0.133 | 6.202 | 4 |
| U3Peak7-8Dur | 0.167 | n/a | 0.167 | n/a | n/a | 1 |

**TABLE S2.**
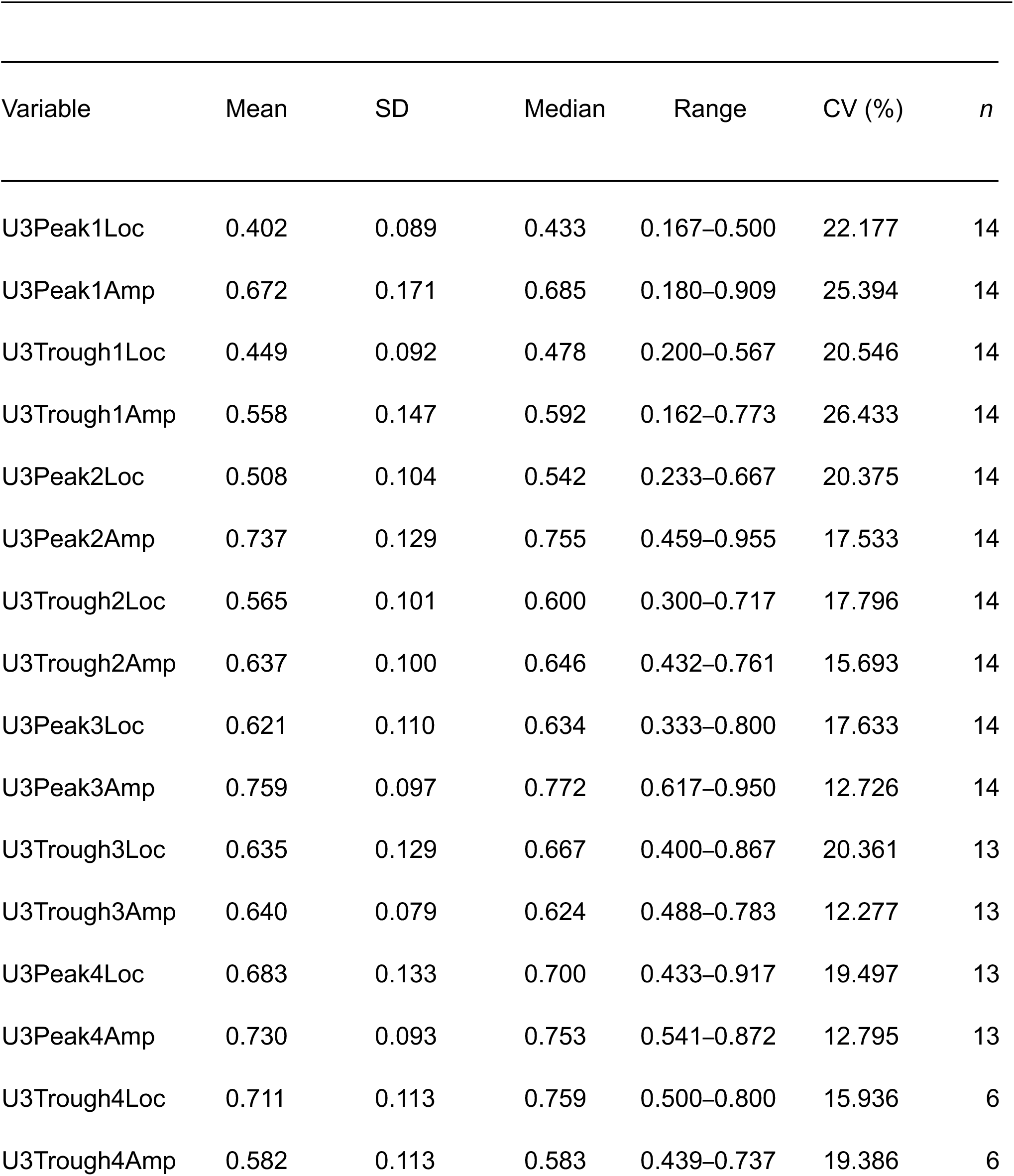
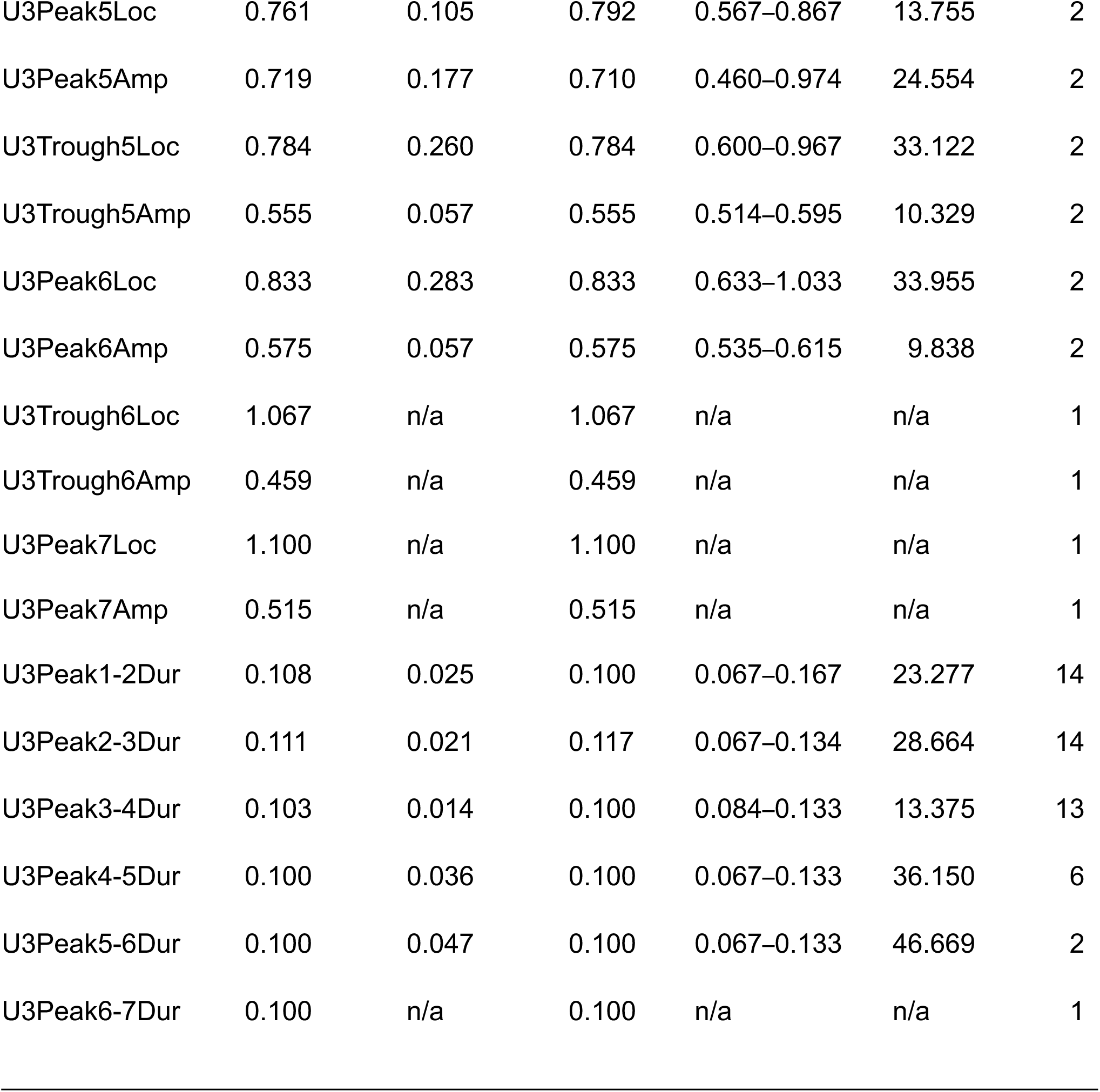
*Microlophus bivitattus* signature display descriptive statistics for the highly-variable Unit 3. Abbreviations as in Table S1.

| Variable | Mean | SD | Median | Range | CV (%) | *n* |
|---|---|---|---|---|---|---|
| U3Peak1Loc | 0.402 | 0.089 | 0.433 | 0.167–0.500 | 22.177 | 14 |
| U3Peak1Amp | 0.672 | 0.171 | 0.685 | 0.180–0.909 | 25.394 | 14 |
| U3Trough1Loc | 0.449 | 0.092 | 0.478 | 0.200–0.567 | 20.546 | 14 |
| U3Trough1Amp | 0.558 | 0.147 | 0.592 | 0.162–0.773 | 26.433 | 14 |
| U3Peak2Loc | 0.508 | 0.104 | 0.542 | 0.233–0.667 | 20.375 | 14 |
| U3Peak2Amp | 0.737 | 0.129 | 0.755 | 0.459–0.955 | 17.533 | 14 |
| U3Trough2Loc | 0.565 | 0.101 | 0.600 | 0.300–0.717 | 17.796 | 14 |
| U3Trough2Amp | 0.637 | 0.100 | 0.646 | 0.432–0.761 | 15.693 | 14 |
| U3Peak3Loc | 0.621 | 0.110 | 0.634 | 0.333–0.800 | 17.633 | 14 |
| U3Peak3Amp | 0.759 | 0.097 | 0.772 | 0.617–0.950 | 12.726 | 14 |
| U3Trough3Loc | 0.635 | 0.129 | 0.667 | 0.400–0.867 | 20.361 | 13 |
| U3Trough3Amp | 0.640 | 0.079 | 0.624 | 0.488–0.783 | 12.277 | 13 |
| U3Peak4Loc | 0.683 | 0.133 | 0.700 | 0.433–0.917 | 19.497 | 13 |
| U3Peak4Amp | 0.730 | 0.093 | 0.753 | 0.541–0.872 | 12.795 | 13 |
| U3Trough4Loc | 0.711 | 0.113 | 0.759 | 0.500–0.800 | 15.936 | 6 |
| U3Trough4Amp | 0.582 | 0.113 | 0.583 | 0.439–0.737 | 19.386 | 6 |
| U3Peak5Loc | 0.761 | 0.105 | 0.792 | 0.567–0.867 | 13.755 | 2 |
| U3Peak5Amp | 0.719 | 0.177 | 0.710 | 0.460–0.974 | 24.554 | 2 |
| U3Trough5Loc | 0.784 | 0.260 | 0.784 | 0.600–0.967 | 33.122 | 2 |
| U3Trough5Amp | 0.555 | 0.057 | 0.555 | 0.514–0.595 | 10.329 | 2 |
| U3Peak6Loc | 0.833 | 0.283 | 0.833 | 0.633–1.033 | 33.955 | 2 |
| U3Peak6Amp | 0.575 | 0.057 | 0.575 | 0.535–0.615 | 9.838 | 2 |
| U3Trough6Loc | 1.067 | n/a | 1.067 | n/a | n/a | 1 |
| U3Trough6Amp | 0.459 | n/a | 0.459 | n/a | n/a | 1 |
| U3Peak7Loc | 1.100 | n/a | 1.100 | n/a | n/a | 1 |
| U3Peak7Amp | 0.515 | n/a | 0.515 | n/a | n/a | 1 |
| U3Peak1-2Dur | 0.108 | 0.025 | 0.100 | 0.067–0.167 | 23.277 | 14 |
| U3Peak2-3Dur | 0.111 | 0.021 | 0.117 | 0.067–0.134 | 28.664 | 14 |
| U3Peak3-4Dur | 0.103 | 0.014 | 0.100 | 0.084–0.133 | 13.375 | 13 |
| U3Peak4-5Dur | 0.100 | 0.036 | 0.100 | 0.067–0.133 | 36.150 | 6 |
| U3Peak5-6Dur | 0.100 | 0.047 | 0.100 | 0.067–0.133 | 46.669 | 2 |
| U3Peak6-7Dur | 0.100 | n/a | 0.100 | n/a | n/a | 1 |

**TABLE S3.** Unit-based descriptive statistics for *Microlophus habelii* and *M. bivitattus* two-bob displays. For each species, six subjects provided one mean value per variable. Abbreviations as in Table S1.

| Species: *Microlophus habelii* |  |  |  |  |  |
| Variable | Mean | SD | Median | Range | CV (%) |
|---|---|---|---|---|---|
| Bob1Dur | 0.167 | 0.000 | 0.167 | 0.167–0.167 | 0.122 |
| Bob2Dur | 0.241 | 0.068 | 0.214 | 0.183–0.367 | 28.231 |
| DisplayDur | 0.408 | 0.068 | 0.381 | 0.434–0.534 | 16.693 |
| Peak1Amp | 0.743 | 0.118 | 0.764 | 0.572–0.852 | 15.913 |
| Peak2Amp | 0.949 | 0.119 | 1.000 | 0.706–1.000 | 12.541 |
| Species: *Microlophus bivitattus* |  |  |  |  |  |
| Variable | Mean | SD | Median | Range | CV (%) |
| Bob1Dur | 0.150 | 0.030 | 0.159 | 0.100–0.184 | 19.869 |
| Bob2Dur | 0.181 | 0.036 | 0.167 | 0.151–0.250 | 19.664 |
| DisplayDur | 0.331 | 0.046 | 0.325 | 0.284–0.417 | 14.017 |
| Peak1Amp | 0.713 | 0.134 | 0.685 | 0.570–0.912 | 18.868 |
| Peak2Amp | 0.969 | 0.077 | 1.000 | 0.812–1.000 | 7.945 |

**TABLE S4.** Eigenvalues, percent variance, and cumulative percent variance in principal components with Eigenvalues ≥ 1.0 for 12 unit-based measures in Unit 3 of our sample of signature displays (Table S2). Thirteen male *M. habelii* and 8 male *M. bivitattus* contributed a mean value to each measure, and the analysis was restricted to displays in which Unit 3 exhibited 3 bobs.

|  | Rotated sums of squared loadings |  |  |
| Principal component | Eigenvalue | Variance % | Cumulative % |
|---|---|---|---|
| PC1 | 6.821 | 56.844 | 56.844 |
| PC2 | 2.137 | 17.807 | 74.651 |
| PC3 | 1.172 | 9.768 | 84.419 |

**TABLE S5.**
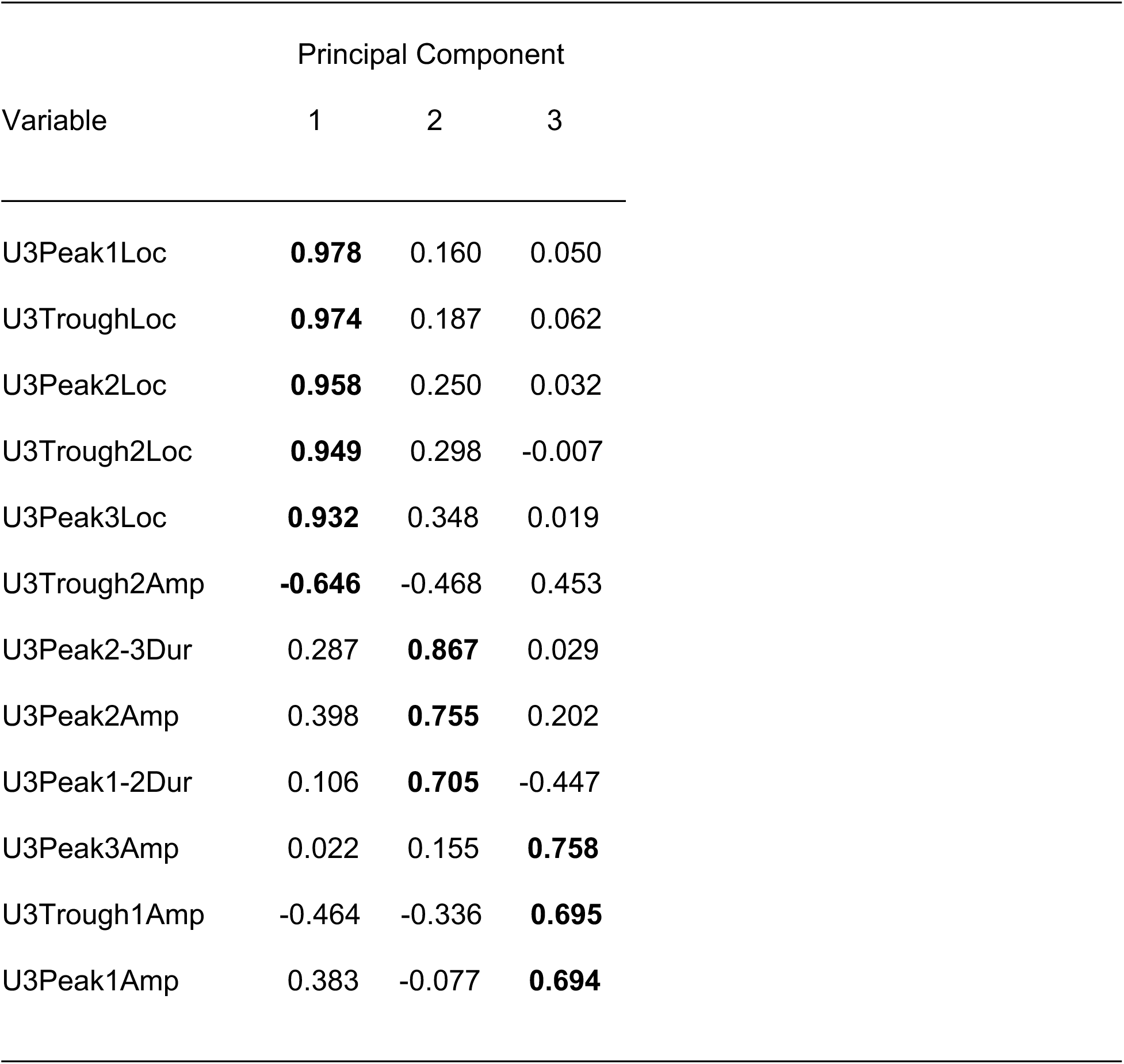
Relationships of Varimax-rotated principal components (PCs) to 12 unit-based variables in Unit 3 of 13 *M. habelii* and 8 *M. bivitattus* signature displays (Table 2). Variables with the most heavily weighted factor loadings in each component are shown in bold. Abbreviations: U3 = Unit 3, Loc = time-location in the display of the measure indicated, Amp = amplitude standardized on a scale of 0-1, Dur = duration of the measure indicated.

|  | Principal Component |  |  |
| Variable | 1 | 2 | 3 |
|---|---|---|---|
| U3Peak1Loc | **0.978** | 0.160 | 0.050 |
| U3TroughLoc | **0.974** | 0.187 | 0.062 |
| U3Peak2Loc | **0.958** | 0.250 | 0.032 |
| U3Trough2Loc | **0.949** | 0.298 | -0.007 |
| U3Peak3Loc | **0.932** | 0.348 | 0.019 |
| U3Trough2Amp | **-0.646** | -0.468 | 0.453 |
| U3Peak2-3Dur | 0.287 | **0.867** | 0.029 |
| U3Peak2Amp | 0.398 | **0.755** | 0.202 |
| U3Peak1-2Dur | 0.106 | **0.705** | -0.447 |
| U3Peak3Amp | 0.022 | 0.155 | **0.758** |
| U3Trough1Amp | -0.464 | -0.336 | **0.695** |
| U3Peak1Amp | 0.383 | -0.077 | **0.694** |

**TABLE S6.** Standardized canonical discriminant function coefficients show the contribution of each principal component (PC) to the function that classified bobbing displays to species (see Table 2).

|  | Discriminant | Test of Equality of Group Means |  |  |
|  | Function | Wilks’ |  |  |
| PC | 1 | λ | *F* | *P* |
|---|---|---|---|---|
| PC1 | 1.347 | 0.353 | 34.762 | < 0.00005 |
| PC2 | 1.135 | 0.796 | 4.855 | < 0.05 |
| PC3 | 0.131 | 0.998 | 0.041 | > 0.05 |

**TABLE S7.** Eigenvalues, percent variance, and cumulative percent variance in principal components with Eigenvalues ≥ 1.0 for 13 Fourier transform-based measures in Unit 3 of our sample of signature displays (see Table 3). Thirteen male *M. habelii* and 8 male *M. bivitattus* contributed a mean value to each measure, and the analysis was restricted to displays in which Unit 3 exhibited 3 bobs.

|  | Rotated sums of squared loadings |  |  |
| Principal component | Eigenvalue | Variance % | Cumulative % |
|---|---|---|---|
| PC1 | 5.347 | 41.131 | 41.131 |
| PC2 | 2.657 | 20.435 | 61.566 |
| PC3 | 1.696 | 13.047 | 74.613 |
| PC4 | 1.208 | 9.294 | 83.907 |

**TABLE S8.**
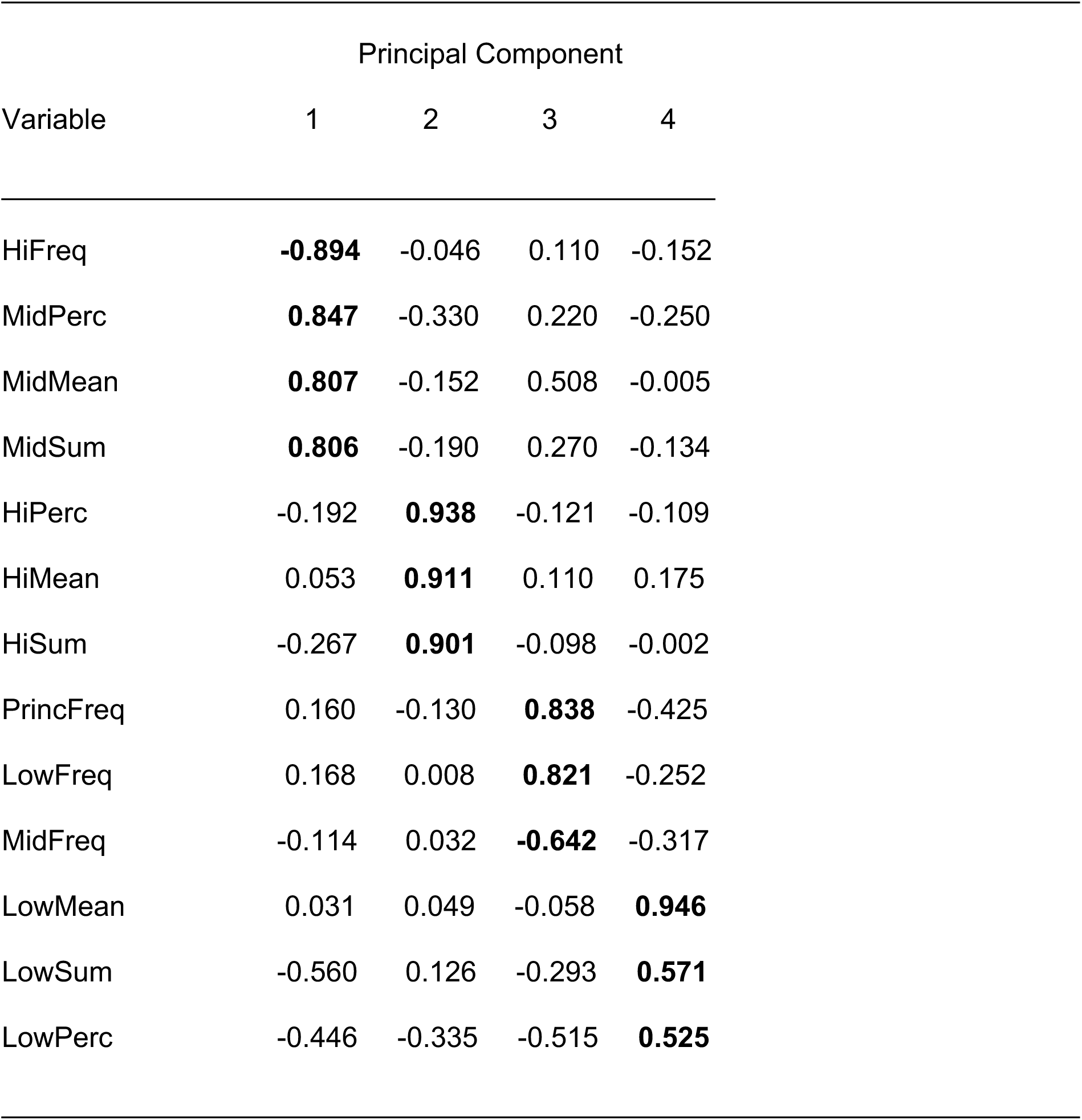
Relationships of Varimax-rotated principal components (PCs) to 13 Fourier-Transform-based measures of *M. habelii* and *M. bivitattus* signature displays (see Table 3). Variables with the most heavily weighted factor loadings in each PC are shown in bold. Abbreviations for measures described in Table 1. Legend as in Table S4.

**TABLE S9.** Standardized canonical discriminant function coefficients show the contribution of each principal component (PC) to the function that classified bobbing displays to species (see Table 3). Legend as in Table S4.

|  | Discriminant | Test of Equality of Group Means |  |  |
|  | Function | Wilks’ |  |  |
| PC | 1 | λ | *F* | *P* |
|---|---|---|---|---|
| PC1 | 1.096 | 0.525 | 17.201 | < 0.001 |
| PC2 | -0.614 | 0.915 | 1.775 | > 0.05 |
| PC3 | 0.624 | 0.911 | 1.846 | > 0.05 |
| PC4 | -0.509 | 0.943 | 1.148 | > 0.05 |

**TABLE S10.** Eigenvalues, percent variance, and cumulative percent variance in principal components with Eigenvalues ≥ 1.0 for 17 unit-based measures in Unit 3 of our sample of signature displays (Table 4). Seven male *M. habelii* and nine male *M. bivitattus* contributed a mean value to each measure, and the analysis was restricted to displays in which Unit 3 exhibited 4 bobs.

|  | Rotated sums of squared loadings |  |  |
| Principal component | Eigenvalue | Variance % | Cumulative % |
|---|---|---|---|
| PC1 | 10.792 | 63.484 | 63.484 |
| PC2 | 2.294 | 13.492 | 76.976 |
| PC3 | 1.413 | 8.312 | 85.289 |

**TABLE S11.** Relationships of Varimax-rotated principal components (PCs) to 17 unit-based variables of signature displays (Table 4). Abbreviations as in Table S2. Legend as in Table S7.

|  | Principal Component |  |  |
| Variable | 1 | 2 | 3 |
|---|---|---|---|
| U3Trough2Amp | **-0.884** | -0.050 | 0.183 |
| U3Trough1Amp | **-0.881** | 0.109 | 0.330 |
| U3Trough3Amp | **-0.850** | -0.129 | -0.090 |
| U3Peak4Loc | **0.787** | 0.489 | 0.352 |
| U3Peak3Loc | **0.777** | 0.488 | 0.355 |
| U3Trough3Loc | **0.769** | 0.493 | 0.364 |
| U3Trough2Loc | **0.754** | 0.521 | 0.337 |
| U3Peak3-4Dur | **0.743** | 0.414 | 0.208 |
| U3Peak2Loc | **0.735** | 0.556 | 0.312 |
| U3Trough1Loc | **0.733** | 0.566 | 0.284 |
| U3Peak1Loc | **0.722** | 0.605 | 0.224 |
| U3Peak1-2Dur | **0.596** | -0.023 | 0.483 |
| U3Peak4Amp | 0.197 | **0.910** | -0.163 |
| U3Peak3Amp | -0.030 | **0.866** | 0.215 |
| U3Peak2Amp | 0.297 | **0.626** | **0.612** |
| U3Peak1Amp | -0.168 | 0.102 | **0.810** |
| U3Peak2-3Dur | 0.563 | 0.099 | **0.654** |

**TABLE S12.** Standardized canonical discriminant function coefficients show the contribution of each principal component (PC) to the function that classified bobbing displays to species (Table 4). Legend as in Table S7.

|  | Discriminant | Test of Equality of Group Means |  |  |
|  | Function | Wilks’ |  |  |
| PC | 1 | λ | *F* | *P* |
|---|---|---|---|---|
| PC1 | 1.539 | 0.607 | 9.076 | < 0.01 |
| PC2 | 1.575 | 0.509 | 13.775 | < 0.005 |
| PC3 | 0.145 | 0.998 | 0.030 | > 0.05 |

**TABLE S13.** Eigenvalues, percent variance, and cumulative percent variance in principal components with Eigenvalues ≥ 1.0 for 13 Fourier transform-based measures in Unit 3 of our sample of signature displays (Table 5). Seven male *M. habelii* and nine male *M. bivitattus* contributed a mean value to each measure, and the analysis was restricted to displays in which Unit 3 exhibited 4 bobs.

|  | Rotated sums of squared loadings |  |  |
| Principal component | Eigenvalue | Variance % | Cumulative % |
|---|---|---|---|
| PC1 | 5.995 | 29.708 | 29.708 |
| PC2 | 1.981 | 21.616 | 51.324 |
| PC3 | 1.806 | 17.987 | 69.311 |
| PC4 | 1.253 | 15.572 | 84.882 |

**TABLE S14.** Relationships of Varimax-rotated principal components (PCs) to 13 Fourier transform-based measures of seven *M. habelii* and nine *M. bivitattus* signature displays (Table 5). Variables with the most heavily weighted factor loadings in each PC are shown in bold. Abbreviations as in Table S1.

|  | Principal Component |  |  |  |
| Variable | 1 | 2 | 3 | 4 |
|---|---|---|---|---|
| MidSum | **0.960** | -0.168 | 0.028 | 0.069 |
| MidPerc | **0.884** | -0.329 | 0.235 | -0.109 |
| MidMean | **0.875** | -0.229 | 0.294 | -0.023 |
| LowPerc | **-0.830** | 0.016 | -0.236 | 0.416 |
| HiFreq | **-0.461** | -0.100 | -0.443 | -0.245 |
| HiSum | -0.155 | **0.893** | -0.349 | 0.047 |
| HiMean | -0.042 | **0.886** | 0.275 | 0.070 |
| HiPerc | -0.359 | **0.885** | -0.201 | -0.062 |
| LowFreq | 0.159 | -0.003 | **0.904** | 0.057 |
| PrincFreq | 0.326 | -0.290 | **0.732** | -0.389 |
| LowSum | -0.421 | 0.334 | **-0.547** | 0.510 |
| MidFreq | 0.088 | -0.156 | 0.153 | **0.834** |
| LowMean | -0.145 | 0.151 | -0.173 | **0.808** |

**TABLE S15.** —Standardized canonical discriminant function coefficients show the contribution of each principal component (PC) to the function that classified bobbing displays to species. In this analysis, PC scores were derived from 13 Fourier transform-based measures of Unit 3 in seven *M. habelii* and nine *M. bivitattus* signature displays (Table 5).

|  | Discriminant | Test of Equality of Group Means |  |  |
|  | Function | Wilks’ |  |  |
| PC | 1 | λ | *F* | *P* |
|---|---|---|---|---|
| PC1 | 1.105 | 0.553 | 11.303 | < 0.005 |
| PC2 | -0.592 | 0.923 | 1.166 | > 0.05 |
| PC3 | 0.855 | 0.820 | 3.077 | > 0.05 |
| PC4 | 0.267 | 0.985 | 0.208 | > 0.05 |

**TABLE S16.** Eigenvalues, percent variance, and cumulative percent variance in principal components with Eigenvalues ≥ 1.0 for 5 unit-based measures of two-bob displays (Table 6). Six male *M. habelii* and six male *M. bivitattus* contributed a mean value to each measure.

|  | Rotated sums of squared loadings |  |  |
| Principal component | Eigenvalue | Variance % | Cumulative % |
|---|---|---|---|
| PC1 | 2.238 | 43.949 | 43.949 |
| PC2 | 1.545 | 31.708 | 75.656 |

**TABLE S17.** Relationships of Varimax-rotated principal components (PCs) to 5 unit-based measures of *M. habelii* and *M. bivitattus* two-bob displays (Table 6). Variables with the most heavily weighted factor loadings in each PC are shown in bold. Abbreviations as in Table S2.

|  | Principal Component |  |
| Variable | 1 | 2 |
|---|---|---|
| DisplayDur | **0.992** | 0.076 |
| Bob2Dur | **0.913** | 0.125 |
| Bob1Dur | **0.577** | -0.103 |
| Peak2Amp | 0.170 | **0.889** |
| Peak1Amp | 0.135 | **-0.874** |

**TABLE S18.** Standardized canonical discriminant function coefficients show the contribution of each principal component (PC) to the function that classified bobbing displays to species. In this analysis, PC scores were derived from 5 unit-based measures of two-bob displays (see Table 6). Six male *M. habelii* and six male *M. bivitattus* contributed one mean value to each of the measures.

|  | Discriminant | Test of Equality of Group Means |  |  |
|  | Function | Wilks’ |  |  |
| PC | 1 | λ | *F* | *P* |
|---|---|---|---|---|
| PC1 | 0.987 | 0.647 | 5.452 | < 0.05 |
| PC2 | -0.308 | 0.977 | 0.234 | > 0.05 |

**TABLE S19.** Eigenvalues, percent variance, and cumulative percent variance in principal components with Eigenvalues ≥ 1.0 for 13 Fourier transform-based measures of two-bob displays (Table 7). Six male *M. habelii* and six male *M. bivitattus* contributed a mean value to each measure.

|  | Rotated sums of squared loadings |  |  |
| Principal component | Eigenvalue | Variance % | Cumulative % |
|---|---|---|---|
| PC1 | 5.370 | 41.202 | 41.202 |
| PC2 | 4.429 | 26.630 | 67.832 |
| PC3 | 2.192 | 24.402 | 92.234 |

**TABLE S20.**
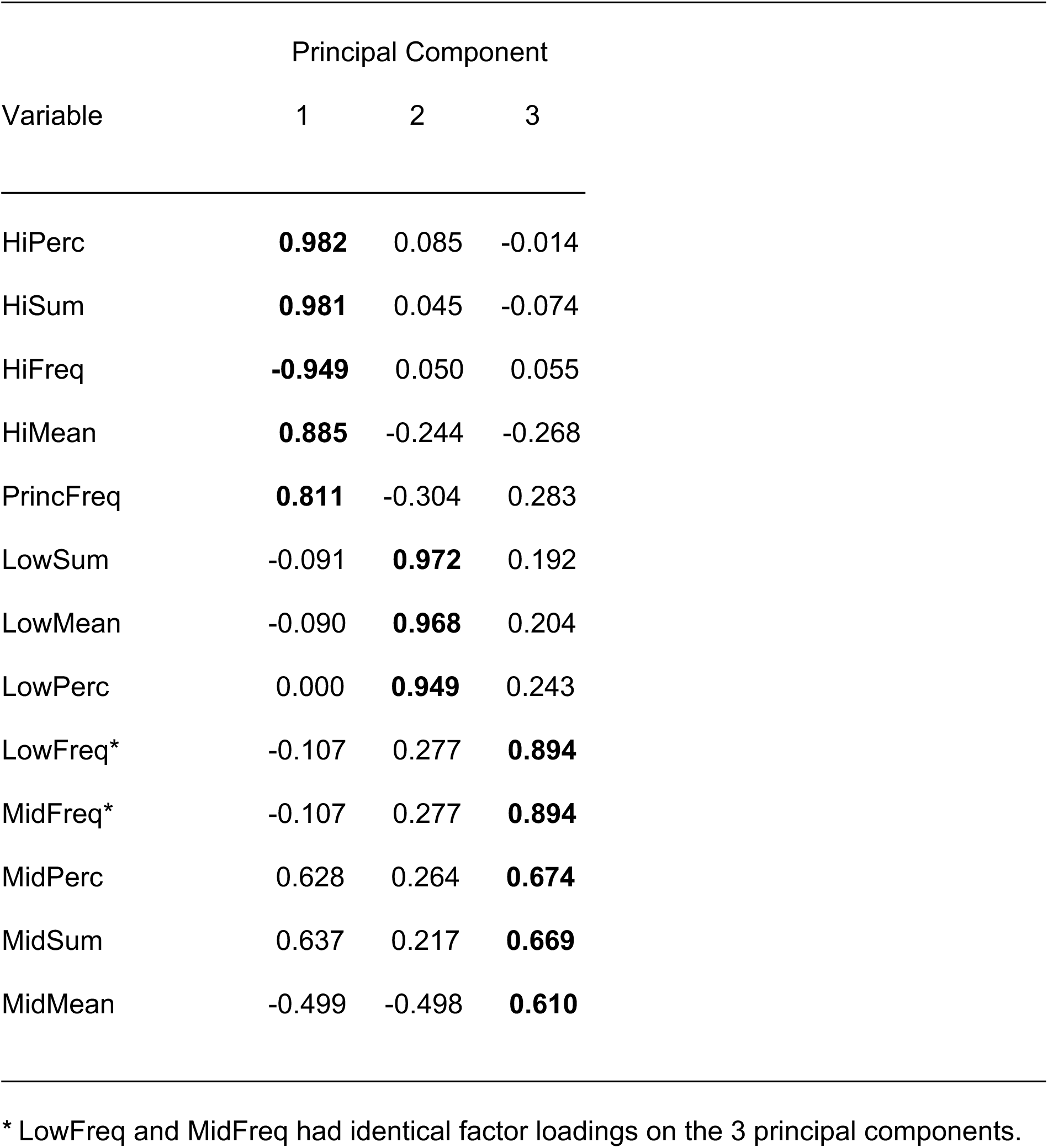
Relationships of Varimax-rotated principal components (PCs) to 13 Fourier transform-based measures of *M. habelii* and *M. bivitattus* two-bob displays (Table 7). Variables with the most heavily weighted factor loadings in each PC are shown in bold. Abbreviations as in Table S1.

|  | Principal Component |  |  |
| Variable | 1 | 2 | 3 |
|---|---|---|---|
| HiPerc | **0.982** | 0.085 | -0.014 |
| HiSum | **0.981** | 0.045 | -0.074 |
| HiFreq | **-0.949** | 0.050 | 0.055 |
| HiMean | **0.885** | -0.244 | -0.268 |
| PrincFreq | **0.811** | -0.304 | 0.283 |
| LowSum | -0.091 | **0.972** | 0.192 |
| LowMean | -0.090 | **0.968** | 0.204 |
| LowPerc | 0.000 | **0.949** | 0.243 |
| LowFreq* | -0.107 | 0.277 | **0.894** |
| MidFreq* | -0.107 | 0.277 | **0.894** |
| MidPerc | 0.628 | 0.264 | **0.674** |
| MidSum | 0.637 | 0.217 | **0.669** |
| MidMean | -0.499 | -0.498 | **0.610** |

\* LowFreq and MidFreq had identical factor loadings on the 3 principal components.

**TABLE S21.** Standardized canonical discriminant function coefficients show the contribution of each principal component (PC) to the function that classified bobbing displays to species. In this analysis, PC scores were derived from 13 Fourier transform-based measures of two-bob displays (Table 7). Six male *M. habelii* and six male *M. bivitattus* contributed one mean value to each of the measures.

|  | Discriminant | Test of Equality of Group Means |  |  |
|  | Function | Wilks’ |  |  |
| PC | 1 | λ | *F* | *P* |
|---|---|---|---|---|
| PC1 | 0.999 | 0.524 | 9.096 | < 0.01 |
| PC2 | 0.178 | 0.992 | 0.080 | > 0.05 |
| PC3 | -0.006 | 1.000 | 0.000 | > 0.05 |

**TABLE S22.** Summary of DFA classification results for *M. habelii* and *M. bivitattus* signature and two-bob displays. Abbreviations: Fourier = Discrete Fourier Transform, Cross-Class = cross-classification. Each subject contributed one mean value per measurement variable; hence, the number of subjects also indicates number of displays contributed to that analysis. *P*-values of DFA classification success determined via Fisher Exact Tests in 2 X 2 contingency tables.

| Display Type | Variable Type | Analysis | # of Unit 3 Bobs | Total # of Subjects | # Displays Correctly Classified | % Displays Correctly Classified | *P*-Value |
|---|---|---|---|---|---|---|---|
| Signature | Units | Original | 3 | 21 | 21 | 100.0% | <0.00001 |
| Signature | Units | Cross-Class | 3 | 21 | 21 | 100.0% | <0.00001 |
| Signature | Fourier | Original | 3 | 21 | 21 | 100.0% | <0.00001 |
| Signature | Fourier | Cross-Class | 3 | 21 | 19 | 90.5% | <0.00001 |
| Signature | Units | Original | 4 | 16 | 16 | 100.0% | <0.0001 |
| Signature | Units | Cross-Class | 4 | 16 | 16 | 100.0% | <0.0001 |
| Signature | Fourier | Original | 4 | 16 | 15 | 100.0% | <0.001 |
| Signature | Fourier | Cross-Class | 4 | 16 | 13 | 90.5% | <0.05 |
| Two-Bob | Units | Original | -- | 12 | 10 | 83.3% | 0.05 < P < 0.01 |
| Two-Bob | Units | Cross-Class | -- | 12 | 7 | 58.3% | >0.05 |
| Two-Bob | Fourier | Original | -- | 12 | 10 | 83.3% | 0.05 < P < 0.01 |
| Two-Bob | Fourier | Cross-Class | -- | 12 | 9 | 58.3% | >0.05 |

## Captions for Supplemental Videos

Video S1. —An adult male *Microlophus habelii* performing a volley of 3 signature displays.

Video S2. —An adult male *Microlophus bivittatus* performing a volley of 3 signature displays.

Video S3. —An adult male *Microlophus habelii* performing 8 two-bob displays.

Video S4. —An adult male *Microlophus bivittatus* performing 2 two-bob displays followed by a signature display.

## Literature Cited

Ali, J.R., and J.C. Aitchison. 2014. Exploring the combined role of eustasy and oceanic island thermal subsidence in shaping biodiversity on the Galápagos. Journal of Biogeography 41:1227–1241.

Barlow, G.W. 1977. Modal action patterns. Pp. 98–134 in How Animals Communicate (T.A. Sebeok, ed.). Indiana University Press, USA.

Benavides, E., R. Baum, H.M. Snell, H.L. Snell and J.W. Sites. 2009. Island biogeography of the Galápagos lava lizards (Tropiduridae: *Microlophus*): Species diversity and colonization of the archipelago. Evolution 63:1606–1626.

Campbell, P., B. Pasch, J.L. Pino, O.L. Crino, M. Phillips, and S.M. Phelps. 2010. Geographic variation in the songs of neotropical singing mice: testing the relative importance of drift and local adaptation. Evolution 64:1955–1972.

Carpenter, C.C. 1966. Comparative behavior of the Galapagos lava lizards (Tropidurus). Pp. 269–273 in The Galápagos: Proceedings of the Galápagos International Scientific Project (R.I. Bowman, ed.). University of California Press, USA.

Carpenter, C.C., and G.G. Grubitz, III. 1961. Time-motion study of a lizard. Ecology 42:199–200.

Carpenter, C.C., and G.W. Ferguson. 1977. Variation and evolution of stereotyped behavior in reptiles. Pp. 335–554 in Biology of the Reptilia: Ecology and Behavior A. Vol. 7 (C. Gans & D. W. Tinkle, eds.). New York: Academic Press.

Clark, D.L., J.M. Macedonia, J.W. Rowe, M.A. Stuart, D.J. Kemp and T.J. Ord. 2015. Evolution of displays in Galápagos lava lizards: Comparative analyses of signalers and robot playbacks to receivers. Animal Behaviour 109:33–34.

Clark, D.L., J.M. Macedonia, J.C. Gillingham, J.W. Rowe, H.J. Kane and C.A. Valle. 2016. Why does conspecific display recognition differ among species of Galápagos lava lizards? A test using lizard robots. Herpetologica 72:47–54.

Clark, D.L., J.M. Macedonia, J.W. Rowe, K. Kamp and C.A. Valle. 2017. Responses of Galápagos lava lizards (*Microlophus bivittatus*) to manipulation of female nuptial coloration on lizard robots. Herpetologica 73:323–330.

Clark, D.L., J.M. Macedonia, J.W. Rowe, M.R. Austin, I.M. Centurione and C.A. Valle. 2019. Galápagos lava lizards (*Microlophus bivittatus*) respond dynamically to displays from interactive conspecific robots. Behavioral Ecology and Sociobiology 76:136.

Clark, D.L., J.M. Macedonia, E.E. Neyer, A.M.E. Mish, J.W. Rowe and C.A. Valle. 2023. Display responses of Galápagos lava lizards (*Microlophus bivittatus*) to manipulation of male shoulder epaulets in conspecific-mimicking robots. Herpetologica 79:37–47.

Clark, D.L., J.M. Macedonia, C.A. Valle and J.W. Rowe. 2026. Marchena Lava Lizards (*Microlophus habelii*) fail to discriminate conspecific from heterospecific bobbing displays as performed by lizard robots. BioRxiv preprint doi: BIORXIV/2026/771420.

Endler, J.A. 1992. Signals, signal conditions, and the direction of evolution. The American Naturalist 139:S125–S153.

Fleishman, L.J. 1988. Sensory and environmental influences on display form in *Anolis auratus*, a grass anole from Panama. Behavioral Ecology and Sociobiology 22:309–316.

Fleishman, L.J., C.A. Perez-Martinez, and M. Leal. 2022. Can sensory drive explain the evolution of visual signal diversity in terrestrial species? A test with *Anolis* lizards. The American Naturalist 200:236–249.

Harris, C.R., K.J. Millman, S.J. van der Walt, … and T.E. Oliphant. 2020. Array programming with NumPy. Nature 585:357–362.

Jenssen, T.J. 1977. Evolution of anoline lizard display behavior. American Zoologist 17:203–215.

Kemp, D.J., F.-K. Batistic, and D.N. Reznick. 2018. Predictable adaptive trajectories of sexual coloration in the wild: Evidence from replicate experimental guppy populations. Evolution 72:2462–2477.

Kizirian, D., A Trager, M.A. Donnelly, and J.W. Wright. 2004. Evolution of Galápagos Island Lava Lizards (Iguania: Tropiduridae: *Microlophus*). Molecular Phylogenetics and Evolution 32:761–769.

Kronforst, M.R., and L.E. Gilbert. 2007. The population genetics of mimetic diversity in *Heliconius* butterflies. Proceedings of the Royal Society B: Biological Sciences 275:493–500.

Ledamoisei, J., B. Buatois, R. Mauxion, C. Andraud, M. McClure, V. Debat, and V. Llaurens. 2025. Sending mixed signals: convergent iridescence and divergent chemical signals in sympatric sister-species of Amazonian butterflies. eLife 14:1– 30.

Losos, J.B. 2009. Lizards in an Evolutionary Tree: Ecology and Adaptive Radiation of Anoles. University of California Press.

Macedonia, J.M., D.L. Clark, M.R. Fonley, I. Centurione, J.W. Rowe and C.A. Valle. 2019. Analysis of bobbing displays in four species of Galápagos lava lizards using conventional and novel quantitative methods. Herpetologica 74:290–300.

Macedonia, J.M., D.L. Clark and M.R. Fonley. 2021. Analysis of bobbing displays in the *grahami* series of anoles from Jamaica and Grand Cayman. Herpetological Monographs 35:65–89.

Macedonia, J.M., D.L. Clark, M.R. Fonley, J.W. Rowe, E.E. Neyer, E.J. Mancero, and C.A. Valle. 2023. They might be giants: Divergence in display structure between two island populations of Galápagos lava lizards (*Microlophus bivitattus*). Herpetologica 79:196–206.

Mann, F., S. Vanjari, N. Rosser, …S. Schulz. 2017. The scent chemistry of *Heliconius* wing androconia. Journal of Chemical Ecology 43:843–857.

Ng, J., E.L. Landeen, R.M. Logsdon, and R.E. Glor. 2012. Correlation between *Anolis* lizard dewlap phenotype and environmental variation indicates adaptive divergence of a signal important to sexual selection and species recognition. Evolution 67:573–582.

Ord, T. J., Blumstein, D. T., & Evans, C. S. 2001. Intrasexual selection predicts the evolution of signal complexity in lizards. Proceedings of the Royal Society B: Biological Sciences 268:737–744.

Ord, T.J., and J.A. Stamps. 2009. Species identity cues in animal communication. American Naturalist, 174, 585–593.

Pröhl, H., R.A. Koshy, U. Mueller, A.S. Rand, and M.J. Ryan. 2006. Geographic variation of genetic and behavioral traits in northern and southern Túngara frogs. Evolution 60:1669–1679.

Ptacek, M.B. 2000. The role of mating preferences in shaping interspecific divergence in mating signals in vertebrates. Behavioural Processes 51:111–134.

Ryan, M.J., and A.S. Rand. 1993. Species recognition and sexual selection as a unitary problem in animal communication. Evolution 47:647–657.

Sanderson, J.A., Z. Xiong, E. Folfas, … D.L. Mahler. 2026. Signal transmission and function in the complex displays of Puerto Rican *Anolis* lizards. Animal Behaviour 239:123683.

Stamps, J.A., and G.W. Barlow. 1973. Variation and stereotypy in the displays of *Anolis aeneus* (Sauria: Iguanidae). Behaviour 47:67–94.

Stanger-Hall, K.F., and J.E. Lloyd. 2015. Flash signal evolution in *Photinus* fireflies: Character displacement and signal exploitation in a visual communication system. Evolution 69:666–682.

Tinghitella, R.M., A.C.R. Lackey, M. Martin, P.D. Dijkstra, J.P. Drury, R. Heathcote, J. Keagy, E.S.C. Scordato, and A.M. Meyers. 2018. On the role of male competition in speciation: A review and research agenda. Behavioral Ecology 29:783–797.

Torres-Carvajal, O. 2024. A new species of lava lizard (Iguanidae: Tropidurinae: *Microlophus*) from the Galápagos. Zootaxa 5428:58–74.

